# First large-scale characterization of food pellet microbiota in wild *Sterechinus neumayeri* across the Western Antarctic Peninsula: a transient, environmentally derived digestive community

**DOI:** 10.64898/2026.12.08.771856

**Authors:** Manon Bayat, Isabelle F. George, Chantal De Ridder, Camille Moreau, Romane Lecocq, Loïc N. michel, Bruno Danis, Ginevra Lilli

## Abstract

Gut microbiota is a key determinant of host fitness and a potential mediator of acclimation to environmental change. Despite its general importance, it remains understudied in wild marine species, including those inhabiting rapidly changing Antarctic ecosystems. Here, the first large-scale characterization of gut microbial communities in wild specimens of the Antarctic sea urchin *Sterechinus neumayeri* is provided, based on sampling across thirteen sites along a 600-km gradient of the Western Antarctic Peninsula. Using 16S rRNA metabarcoding, microbiota associated with food pellets (FP) - a digestive structure formed by encapsulated ingested material - was investigated through two main objectives: (i) characterize their structure and assemblage, and (ii) establish a foundation to evaluate their role in host trophic plasticity and acclimation. FP microbiota showed a high variability primarily structured at the individual level. Its highly diverse composition was markedly distinct from the monodominance of *Candidatus Hepatoplasma* in gut tissue microbiota. Source tracking further indicated that FP communities are largely environmentally derived from the surrounding environment, with sediment as a major source, and structured predominantly by diet, with limited influence of host intrinsic factors. These findings may support FP microbiota as a flexible digestive structure linking environmental microbial pools to host trophic plasticity.

## 1. Introduction

The gut microbiota is increasingly recognized as a fundamental determinant of host fitness, governing essential biological processes including development, immunity, reproduction, behavior, nutrition, and digestion (Gould *et al*. 2018, Sommers *et al*. 2019, Fontaine and Kohl 2020). Beyond these functions, its plasticity has been proposed as a key mechanism underlying host acclimation and, potentially, longer-term adaptation to environmental change. Indeed, microbiota assembly can vary across time, environmental conditions, and stress regimes in many organisms, suggesting a dynamic and responsive system that may facilitate host adjustment through microbiome-mediated processes (Voolstra and Ziegler 2020, Marangon *et al*. 2021, Baldassarre *et al*. 2022, Pinnow *et al*. 2023, Schwob *et al*. 2025). While hosts respond to environmental variability through their own phenotypic plasticity, gut microbiota can shift on much faster timescales, enabling rapid modulation of key physiological functions such as digestion, nutrient assimilation, and metabolic regulation (Voolstra and Ziegler 2020, Pinnow *et al*. 2023, Schwob *et al*. 2025); potentially extending the adaptive potential of the host beyond its intrinsic physiological limits (Marangon *et al*. 2021, Baldassarre *et al*. 2022, Schwob *et al*. 2025).

Despite its essential role, our understanding of host-microbe interactions in non-human organisms remains strongly biased toward domesticated animals and laboratory model organisms, with a pronounced taxonomic bias toward terrestrial mammals (Pascoe *et al*. 2017, Alberdi *et al*. 2020, Avila Santos *et al*. 2023). In contrast, marine species are far less represented, and research in these systems has also largely focused on farmed or commercially important fish species, while wild marine organisms - particularly invertebrates - remain largely understudied (Pascoe *et al*. 2017, Zhang *et al*. 2025). Yet, investigating wild marine species is critical as microbial communities associated with wild hosts often differ substantially from those observed under captive or controlled conditions (Trevelline *et al*. 2019, West *et al*. 2019, Avila Santos *et al*. 2023, Sonnega and Sheriff 2024). Moreover, wild organisms are directly exposed to natural environmental variability and to the accelerating pressures currently reshaping marine ecosystems, including ocean warming and subsequent changes in ecosystems dynamics (Hoegh-Guldberg and Bruno 2010, Doney *et al*. 2012, Smith KE *et al*. 2025). In this context, characterizing gut microbiota in natural populations is therefore critical for understanding host microbe associations under ecologically realistic conditions, and for assessing how these interactions may mediate host responses to environmental changes through trophic flexibility.

Among the marine ecosystems where microbiota-mediated acclimation may be particularly important are polar environments (Bang *et al*. 2018), which are currently undergoing some of the most rapid environmental changes on the planet (Clark *et al*. 2023, Manna *et al*. 2023). The Western Antarctic Peninsula (WAP) is one of the fastest-warming regions globally, where rapid atmospheric and oceanic warming, freshening, and the resulting disruption of sea-ice dynamics are profoundly transforming the physical environment (Constable *et al*. 2014, Siegert *et al*. 2019, Griffiths *et al*. 2024). Faced with these abiotic pressures, some Antarctic benthic species have demonstrated a certain degree of physiological tolerance and acclimation potential - the sea urchin *Sterechinus neumayeri*, for instance, has shown levels of tolerance to ocean warming, acidification, and freshening (Branco *et al*. 2012, Byrne *et al*. 2013, Yu *et al*. 2013, Kapsenberg and Hofmann 2014, Morley *et al*. 2016, Détrée *et al*. 2023). However, beyond direct abiotic pressures, these environmental changes are also reshaping Antarctic ecosystems more broadly, altering food web structure, trophic interactions, and the availability of food resources for resident species. In this context, ecological plasticity - and particularly trophic flexibility - may represent a critical additional level of acclimation, likely mediated by gut microbial communities (Pinnow *et al*. 2023, Schwob *et al*. 2025), yet these mechanisms remain comparatively unexplored in Antarctic benthic fauna.

*Sterechinus neumayeri* is indeed an abundant endemic species widely distributed along the WAP and a central component of Antarctic benthic food webs (Michel *et al*. 2016, Calizza *et al*. 2018, Galloway *et al*. 2024). Beyong its physiological tolerance, this species also exhibits considerable trophic plasticity, consuming a wide range of food items including macroalgae, detritus, diatoms and small invertebrates, with diet composition varying across spatial and temporal scales (Mcclintock 1994, Michel *et al*. 2016, Calizza *et al*. 2018, Rossi *et al*. 2019, Caputi *et al*. 2020, Galloway *et al*. 2024), and even down to the level of individuals (Bayat *et al*. 2026). Such dietary flexibility is particularly advantageous in Antarctic ecosystems characterized by strong seasonal fluctuations in food availability and increasing ecological changes (Michel *et al*. 2016, Calizza *et al*. 2018). Yet, the microbial communities potentially involved in supporting these digestive processes and facilitating host acclimation remain largely uncharacterized for this species - to date, limited to a single study based on three specimens and yielding only phylum-level resolution (Hwengwere *et al*. 2026) - leaving fundamental questions about their diversity, structure, and ecological role entirely unaddressed.

Furthermore, *Sterechinus neumayeri* provides a biological framework for investigating the abovementioned processes. Just like certain other sea urchin species, it exhibits a distinctive digestive physiology characterized by a marked compartmentalization of ingested material. Specialized pharyngeal cells secrete mucus that wraps food fragments; this encapsulation ends by forming pellets that transit through the gut in this form (Holland 2020, Lawrence, Lawrence, and Watts 2020, Green *et al*. 2021, Hakim *et al*. 2021). This physical segregation has been shown to generate two separate microbial habitats within the gut. The transient food pellet-associated community is suggested to represent the primary site of microbial activity; it is enclosed within the mucous envelope, is functionally diverse, and is potentially enriched in taxa specialized in the metabolism of carbohydrates, amino acids, and lipids (Hakim *et al*. 2016, 2019, 2021, Yao *et al*. 2019, Green *et al*. 2021). It is therefore believed to play a central role in the breakdown of complex organic matter, particularly given the limited capacity of sea urchins to produce digestive enzymes (Lasker and Giese 1954, Becker *et al*. 2009, Hakim *et al*. 2016, Holland 2020, Lawrence, Lawrence, and Watts 2020). In contrast, the presence and ecological relevance of gut tissue-associated bacterial communities remain uncertain, as some studies have reported very low bacterial biomass while other have failed to detect those communities (Bengtsson *et al*. 2025). When observed, these communities generally display lower diversity, suggesting potentially distinct ecological roles (Hakim *et al*. 2016, Yao *et al*. 2019, Green *et al*. 2021, 2021). Whether these bacterial assemblages constitute true resident symbionts, and what functional roles they may fulfill, remains obscure.

The transient nature of the food pellet microbiota is particularly relevant in the context of host trophic plasticity and acclimation. Indeed, the regular replacement of food pellets and prolonged, direct contact of bacteria with ingested material within the mucous envelope may allow for a more rapid and efficient reconfiguration of the digestive microbiota than would be possible for a permanent resident community. Therefore, characterizing this unique microbial compartment is essential, not only to deepen knowledge on its structure, but also to further gain insights into how it may facilitate survival of the host in the face of changing foodwebs structure like in Antarctica (Brothers *et al*. 2018, Bengtsson *et al*. 2025).

To date, studies investigating gut microbiota assemblage in echinoids - including their sources, ecological drivers, and variability - remain scarce and are often restricted to controlled conditions, localized obsetvations, or limited sampling efforts (Hakim *et al*. 2016, Brothers *et al*. 2018, Green *et al*. 2021, Rodríguez Barreras *et al*. 2021, Park *et al*. 2023, Rodríguez-Barreras *et al*. 2024, Ruiz-Barrionuevo *et al*. 2024, Bengtsson *et al*. 2025, Redelinghuys *et al*. 2025, Hwengwere *et al*. 2026). Yet, understanding gut microbiota assemblage requires considering both the environmental sources from which microbes enter the digestive tract and the intrinsic and extrinsic drivers that may determine whether these microbes persist, proliferate, or are lost within the host-associated environment (Smith *et al*. 2015). Indeed, increasing evidence suggests that gut microbiota form part of a broader microbial metacommunity linking host-associated and free-living microorganisms (Adair and Douglas 2017, Cleary *et al*. 2019), and that factors such as diet, genotype and sex may interact with microbial communities once they enter the digestive tract, shaping their persistence and relative abundance within food pellets (Cleary *et al*. 2019, Ketchum *et al*. 2021, Rodriguez-Barreras *et al*. 2024, Bengtsson *et al*. 2025, Redelinghuys *et al*. 2025). To address this gap, the present study is therefore based on large-scale sampling of wild specimens of *Sterechinus neumayeri*, along a 600 km north-south gradient in the Western Antarctic Peninsula, encompassing 252 individuals across 13 sites. Accordingly, environmental resetvoirs of microbes were sampled, specifically sediment, seawater and food sources, and extrinsic (diet composition) and host-related (sex, size and genotype) factors were also integrated to microbiota assemblage analyses.

Our objectives were two-fold: i) to provide the fust large-scale characterization of the microbial community associated with food pellets across the WAP, and to confum its distinctiveness from gut tissue microbiota; ii) to establish a strong foundation for further evaluating the potential role of food pellet microbiota in the trophic plasticity and acclimation of *S. neumayeri*. Specifically, the following hypotheses focusing on the food pellet microbiota were tested: food pellet microbiota is distinct from that of gut tissue**(H1);** food pellet microbiota varies across spatial and biological scales (individual vs site) (H2) as a consequence of the interplay between the surrounding environment acting as a source pool for food pellet microbiota (H3) and extrinsinc (host diet) and intrinsic (host genotype, size and sex) factors exerting influence of food pellet microbiota structure and diversity **(H4)**.

## 2. Material and Methods

### 2.1 Sample collection

Samples of *S. neumayeri* were collected along the Western Antarctic Peninsula (WAP) during two research expeditions: TANGO I (Febrnary-March 2023; Danis *et al*. 2023) and TANGO2 (Febrnary-March 2024; Danis *et al*. 2024). Thirteen sampling sites were distributed across six regions (Fig. 1), separated by distances ranging from a few hundred meters to approximately 600 kilometers (Danis *et al*. 2023, 2024). These sites encompassed a wide range of environmental conditions, including variability in glacier activity and ice disturbance, current regimes, seafloor characteristics, and benthic communities composition, even within a same region (Danis *et al*. 2023, 2024). Sampling was handled by scuba divers operating from the research vessel *Aust*^*r*^*alis*, a fully equipped motorsailer. At each site, 20 to 30 individuals were collected at shallow depth (5 to 30 m), resulting in a total of 333 specimens collected across both expeditions. Of these, 252 samples were retained for the present study, selected to achieve a maximum of 20 individuals per site, as the remaining specimens were allocated to other analyses. Onboard, sea urchins were measured to record ambitus diameter (the widest horizontal circumference of the external skeleton) and height, before dissection. Using sterile dissection tools, food pellets (hereafter referred to as “FP” samples) were first collected, followed by gut tissues (hereafter “GUT” samples), which were rinsed with sterile water to remove any residual food material. In parallel, three replicate samples of sediment, sea water, and various algae morphotypes (hereafter “ENV” samples) were collected at each site in the close vicinity of the sea urchin sampling area, near the seafloor, to characterize surrounding microbial communities. It yielded a total of 36 sediment, 39 seawater and 156 algal samples (Table S1). Seawater samples were filtered onboard using a filtration manifold fitted with 0.2 µm Sartorius filters. All FP, GUT, and ENV samples were preserved separately in Eppendorf tubes containing RNAlater, held at 4°C for 24 hours, and subsequently stored at −20°C until DNA extraction. All dissection tools were sterilized between specimens, tissue types, and environmental samples using a three-step protocol consisting of rinsing in absolute ethanol, then in sterile water, followed by brief exposure to a glass micro-bead sterilizer (Micro Bead Sterilizer, Sigma-Aldrich, St. Louis, MO, USA; cat. No. Z378569).

**Fig. 1.**
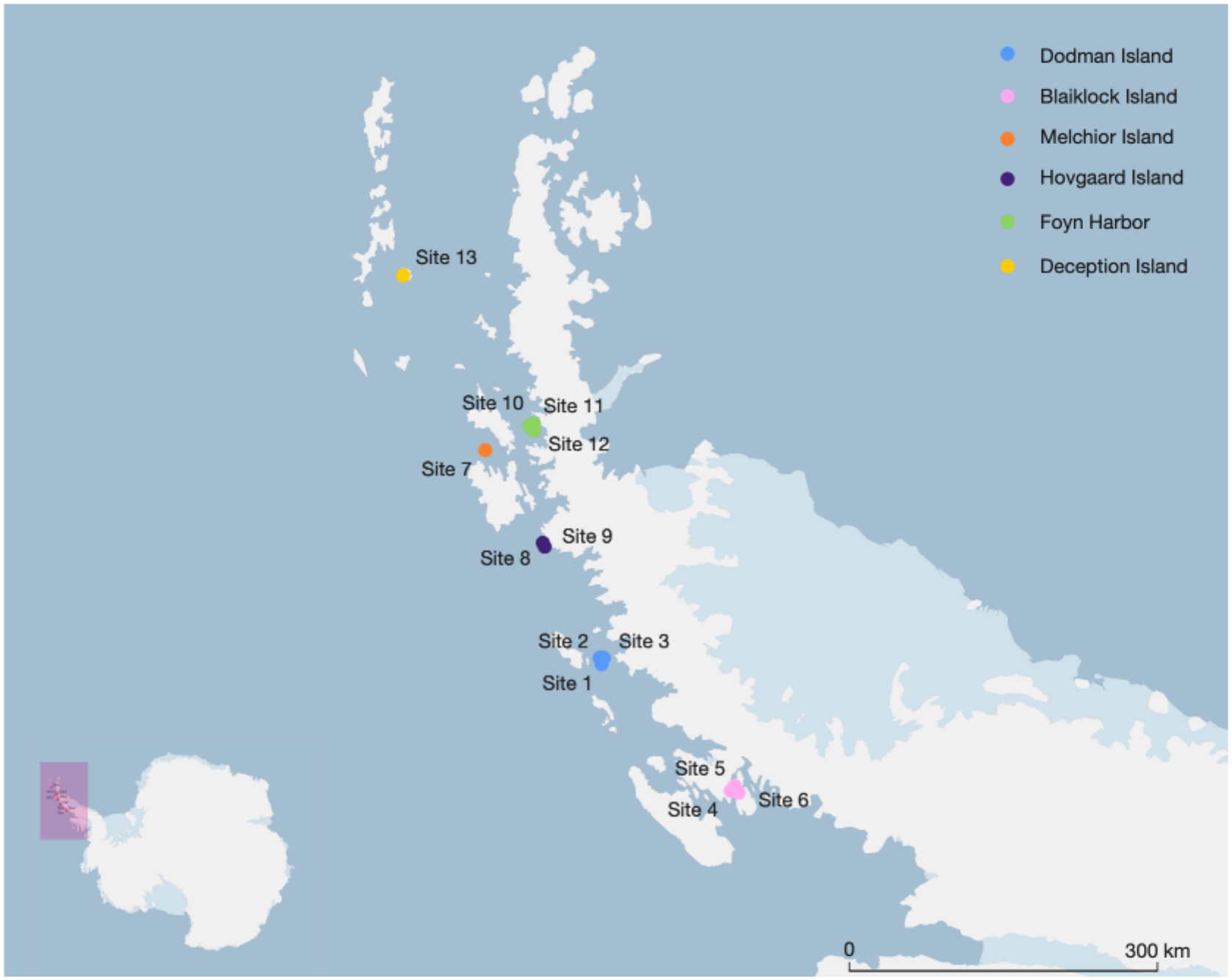
Map presenting the thirteen sites sampled through the six regions situated along the Western Antarctic Peninsula, during TANGOI (2023) and TANG02 (2024) expeditions. Map created using QGIS, with data provided by Quantarctica (Matsuoka et al. 2021). **Alt text:** Map showing the geographic distribution of sampling sites in Antarctica, with thirteen sites grouped across six locations along the Western Antarctic Peninsula, and an inset locating the study area, within the continent.

In order to characterize the sex of each individual, histological sections of the 252 specimens were prepared by adapting the procedure described by Nunes and Jangoux (2004). For each sample preserved in ethanol, a small piece of gonad was dehydrated in butanol, embedded in paraffin wax, cut into 5-mm thick sections, stained with Masson’s Trichome (Gabe, 1968) and observed under a light microscope.

### 2.2 Host genotype data using Restriction-site Associated DNA (2b-RAD) sequencing

As mentioned previously, genetic relatedness among individuals has been identified as a key factor shaping gut microbiota diversity and structure across a wide range of organisms. Accordingly, 2b Restriction-site Associated DNA (2b-RAD) sequencing was used to genotype each *S. neumayeri* specimens, enabling host genotype to be included in the analyses as an intrinsic factor potentially driving food pellet microbiota diversity and structure.

#### DNA extraction

The E.Z.N.A. Tissue DNA Kit (Omega Bio-tek, Inc., Norcross, GA, USA) was used to isolate DNA of the 252 sea urchin samples following the manufacturer’s protocol. DNA was extracted from the muscular ring at the basis of the spine. DNA concentration was measured for each sample using the dsDNA High Sensitivity (HS) Assay Kit (Invitrogen ThermoFisher Scientific, MA, USA) and a Qubit Fluorometer (Thermo Fisher Scientific).

#### 2b-RAD libray preparation and sequencing

Libraries were prepared following the 2b-RAD protocol developed by Wang et al. (2012) at Senckenberg am Meer, in Wilhelmshaven, Germany. For each sample, 150 ng of DNA was utilized. Based on the concentration of each extract, the corresponding volume was transferred and evaporated on a heat block at 60°C for 2 h to remove water. DNA was digested using 0.5 µl ofBcgI restriction enzyme (New England Biolabs, Ipswich, MA, USA) with 0.6 µl of l0X NEBuffer 3.1 and 0.1875 µl of320 µMSAM (S adenosylmethionine) in a total volume of 6 µI. Digestion was performed for 1 h at 37°C, followed by 20 min at 65°C for enzyme inactivation. Digested products were ligated at 25°C for 2 h (and inactivated at 65°C for 20 min) using a master mix containing 0.5 µl of 10 nM ATP, 1 µl ofT4 DNA ligase, 2 µl of l0X T4 Buffer, and 1 µl each of specific (R) and non-specific (F) adapters.

DNA fragments resulting from the digestion were amplified via a 2-step PCR (8 µl of template, 1 µl of specific index primer, 0.5 µl of each of Pri IC1-P5!P7, and 10 µl of 2x Phusion Green Hot Start II High Fidelity PCR Master Mix; ThermoFisher Scientific). Cycling conditions included: 98°C for 1 min; 20 cycles of 98°C for 10 sand 72°C for 15 s; and a final extension at 72°C for 5 min. Amplification success and fragment sizes were verified on a 1% agarose gel. Based on band intensity, 1-4 µl of PCR product per sample was pooled, separated on a 4% agarose gel, and purified using the Monarch DNA Gel Extraction Kit (New England Biolabs). Following quantification with the Qubit™ dsDNA Assay Kit, the final library (n = 252) was initially screened using an Illumina MiSeq sequencer (NanoK.it, IM reads) for quality control. Final paired-end sequencing was conducted on an lllumina NextSeq 500 sequencer at the Carl von Ossietzky Universität Oldenburg, Germany.

#### Genotype calling and filtering

Raw reads were demultiplexed by the sequencing facility. Quality assessment was performed via FASTQC, and reads were processed using the 2bRADpp pipeline (https://github.com/pmartinezarbizu/2bRADpp). Paired-end reads were merged and adapters trimmed using the BBMap package (Bushnell 2015). Reads with an average Phred score Q < 30 and PCR duplicates were removed. De novo locus assembly and genotyping were performed using Stacks v2.68 (Catchen *et al*. 2013). The pipeline parameters (m, M, and n) were optimized following Rochette and Catchen (2017) using a subset of 24 representative high-coverage samples. Iterative testing of M and n (values 1-9, where M = n and m = 3) identified the optimal configuration based on the number of polymorphic loci shared by 80% of individuals (r80) and SNP distribution. Final parameters were set to: m = 3, M = 2, and n = 2. To minimize noise and computational demand, the catalog (cstacks) was constructed using only the six highest-coverage samples per site (n = 78). Final filtering via the populations module retained loci present in 80% of individuals with a minor allele frequency (MAF) > 1%. Loci with observed heterozygosity> 60% were excluded to account for potential paralogs, and only one random SNP per locus was retained to mitigate linkage disequilibrium. Individuals with> 20% missing data were removed. To avoid a priori bias, no population map was specified during filtering. The final SNP genotype table (Genepop format) was imported from Stacks and used for processing the genetic distance matrix between individuals necessary to downstream analyses.

### 2.3 Host microbiota data using 16S rRNA amplicon sequencing

#### DNA extraction

DNA extraction was performed on the 252 FP, 252 GUT and 231 ENV samples using the DNeasy PowerSoil DNA extraction kit (QIAGEN) following the manufacturer’s protocol, with specific modifications: i) samples were heated on PHMT Thermoshaker (Grant) for 10 minutes and subsequently shaken for 20 minutes using a horizontal vortex adapter to enhance tissue lysis, and ii) final DNA elution was performed twice using 100 µl of the kit-provided elution buffer, with a 10-min incubation at room temperature between elutions. Prior to PCR amplification and sequencing, DNA extracts were further purified using the DNeasy PowerClean Pro Cleanup Kit (QIAGEN), following the manufacturer’s instructions with minor modifications. Specifically, the final elution step was repeated twice using 70 µL of elution buffer, with a 10-min incubation at room temperan1re between elutions. Negative controls were included in each extraction batch to monitor potential contamination. DNA concentrations were quantified using the Qubit High Sensitivity dsDNA Assay Kit on a Qubit 4.0 fluorometer, according to the manufacturer’s protocol. Purified DNA was stored at−20 °Cuntil library preparation and sequencing.

#### 16S amplicon library preparation and sequencing

Library preparation and sequencing ofFP, GUT, ENV and blanks samples followed the same process, and were carried out by AllGenetics & Biology SL (www.allgenetics.eu) as follows. The V4-V5 region of the 16S rRNA gene was amplified using the primers 515F-Y (5’ GTGYCAGCMGCCGCGGTAA 3’) (Parada, Needham, and Fuhrman 2016) and 928R (5’ CCCCGYCAATTCMTTTRAGT 3’) (Tamaki *et al*. 2011). In the first amplification step, PCRs were carried out in a final volume of 12.5 µL, containing 1.25 µL of template DNA, 0.5 µM of the primers, 3.13 µL of Supreme NZYTaq 2x Green Master Mix (NZYTech), and ultrapure water up to 12.5 µL. The reaction mixture was incubated as follows: an initial denaturation at 95 °C for 5 min, followed by 25 cycles of95 °C for 30 s, 52 °C for 45 s, 72°C for 45 s, and a final extension step at 72 °C for 7 min. Samples that failed to produce a sharp band in the agarose gels were repeated by either doubling the amount of template DNA and the amount of Supreme NZYTaq 2x Green Master Mix (NZYTech) or by diluting the samples 1:2 prior to PCR and doubling the amount of Supreme NZYTaq 2x Green Master Mix (NZYTech). The oligonucleotide indices (barcodes) that are required for multiplexing different libraries in the same sequencing pool were attached in a second amplification step, carried out in a final volume of 25 µL, containing 2.5 µL of PCR product from the first amplification step, 1 µM of the dual-indexed primers, 6.5 µL of Supreme NZYTaq 2x Green Master Mix (NZYTech), and ultrapure water up to 25 µL. The reaction mixture was incubated as follows: an initial denaturation at 95 °C for 5 min, followed by 5 cycles of 95 °C for 30 s, 60 °C for 45 s, 72 °C for 45 s, and a final extension step at 72 °C for 7 min. A negative control that contained no DNA (BPCR) was included in every PCR round to check for contamination during library preparation. The library size was verified by running the libraries on 3% agarose gels stained with GreenSafe (NZYTech) and imaging them under UV light. The libraries were then purified using the Mag-Bind RXNPure Plus magnetic beads (Omega Bio-tek), following the instructions provided by the manufacturer. Purified libraries were pooled in equimolar amounts after quantification with the Qubit dsDNA HS Assay (Thermo Fisher Scientific). The pool was sequenced in a fraction of a NovaSeq PE250 flow cell (Illumina) aiming for a total output of 18 gigabases.

#### Processing and filtering of 16S amplicon sequences

The 16S rRNA gene amplicon sequences from FP, GUT, ENV and blanks samples were processed separately using the DADA2 pipeline (Callahan *et al*. 2016), following the removal of potential adapter dimers with Cutadapat (Martin 2011). Primer sequences were removed and trimming parameters were optimized based on quality profiles for each dataset (FP, GUT and ENV: truncLen at 250, maxEE at 2, truncQ at 2, maxN at 0). Error-rate learning, sequence inference, paired-end read merging, and chimera removal were performed using default DADA2 settings. Taxonomic assignment was conducted using the naïve Bayesian RDP classifier implemented in DADA2, with reference to the SILVA rRNA database (release vl38.2: Chuvochina et al., 2026). Amplicon sequence variants (ASVs) were classified to the Kingdom, Phylum, Class, Order, Family and Genus levels. Final dataset refinement involved several filtering steps applied to the ASV table: i) removal of ASVs represented by fewer than 3 reads across all samples, ii) exclusion of ASVs assigned to Mitochondria, Chloroplasts, Archaea and Eukaryotes, and iii) removal of contaminant ASVs using the *decontam* R package (Davis *et al*. 2018), based on the prevalence method with extraction and PCR blanks (probability threshold= 0.5). FP and ENV datasets were subsequently normalized by rarefaction to a minimum of3000 reads per sample. Due to lower coverage of the GUT dataset, this was rarefied to 1000 reads per sample. All subsequent analyses were performed on those rarefied datasets. In line with the objectives of the study, FP and GUT datasets as well as FP and ENV datasets were additionally merged to enable analyses of bacterial community composition.

### 2.4 Analyses of bacterial communities

This section outlines the analytical framework used to address the four hypotheses, in line with the aims of characterizing the structure and assemblage ofFP microbiota and evaluating its variability according to environmental sources and drivers. To address H4, the relationship between FP microbiota and extrinsic and intrinsic factors was evaluated. Host diet was considered as extrinsic factor with data derived from Bayat *et al*. (2026), where this was characterized using COI metabarcoding data on the same FP samples investigated in this study. Host genotype, sex and size were all factors included in the analysis as intrinsic drivers ofFP microbiota composition. As metric of host genotype, the genetic distance matrix obtained as described in section 2.2 was used.

#### Alpha diversity and core microbiota analyses

Alpha diversity of bacterial communities was calculated on rarefied ASV datasets using the Shannon diversity index. Differences in Shannon diversity between FP and GUT microbiota were assessed using a paired Wilcoxon signed-rank test, as both sample types were obtained from the same individuals (Hl). Variation in FP microbiota Shannon diversity across sites was evaluated using a Kruskal-Wallis test (H2), as well as for differences in Shannon diversity among FP microbiota and environmental source communities (sediment, seawater, and macroalgae; ENV dataset) (H3). To evaluate the influence of extrinsic and intrinsic factors on FP microbiota alpha diversity (H4), Mantel tests were used to test whether inter-individual differences in FP microbiota alpha diversity were associated with inter-individual differences in host diet diversity and host genetic distance. The effects of host body size and sex on FP microbiota Shannon diversity were assessed using linear mixed-effects models.

To examine shared and unique bacterial genera between FP and GUT and between the former and potential environmental sources (sediment, water and macroalgae; ENV dataset), Venn diagrams were generated using the *venn()* function from the venn R package (Dusa 2024).

In addition, the core microbiota of each gut structure - defined as the set of bacterial taxa characteristic of a host species or environment (Neu, Allen, and Roy 2021) - was identified. Core taxa were determined by combining their frequency of occurrence across samples and their relative abundance, using the *core_members()* function from the microbiome R package (Lahti *et al*. 2017) applied to rarefied datasets at genus-aggregated level. For each gut structure, bacterial genera occurring in at least 75% of individuals and representing more than 0.01% of the relative abundance were considered members of the core microbiota as in Lilli *et al*. (2023).

#### Beta diversity and source tracking analyses

Inter-individual dissimilarities in bacterial community composition (beta diversity) were calculated over the two datasets (FP-GUT and FP-ENV) by Atchinson distance (Aitchison *et al*. 2000) on ASV counts transformed by centered log-ratio, according to the compositional data analysis framework indicated in Gloor *et al*. (2017). Microbiota dissimilarities were visualized using a principal component analysis (PCA) based on Aitchison distances. A distance-based Welch-MANOVA - implemented with the *WdS*.*test()* function from the WdStar package (Hamidi *et al*. 2019) - was performed to test whether dissimilarities in microbiota composition were different between gut structures (i.e. FP versus GUT samples, Hl) and between FP and the potential environmental sources (sediment, water and macroalgae, H3). Prior to this analysis, multivariate homogeneity of group dispersions was assessed and the significance of dispersion differences between sample types was tested respectively using the *betadisper()* and *permutest()* function from the vegan R package (Oksanen, Blanchet, and Friendly 2019).

To determine whether variability in FP microbiota composition was primarily driven by differences among sites or by inter-individual variability within sites (H2), a linear mixed-effects model was used. For each sample, the distance to the centroid of its site (i.e., the average community composition at that site, based on Aitchison distances) was calculated and used as a measure of microbiota dispersion. Site was included as a random intercept to partition the total variance in dispersion into within-site (among individuals) and between site components. This approach allows quantifying the relative contribution of inter-individual variability within sites versus differences among sites to overall microbiota variation. In this framework, higher variance attributed to the residual term reflects greater inter-individual variability within sites, whereas variance attributed to the random effect reflects differences among sites.

To further investigate the contribution of surrounding environmental microbial communities to FP microbiota (H3), microbial source tracking was performed using rarefied count data with FEAST R package (Shenhav *et al*. 2019). FEAST is an expectation-maximization-based method that takes as input a microbial community, the sink, as well as separate groups of potential source environments and estimates the fraction of the sink community that was contributed by each of the source environments (Shenhav *et al*. 2019). FP samples were treated as sinks, whereas bacterial communities from algae, sediment, and seawater were considered potential sources. FEAST analyses were run under an expectation-maximization (EM) framework using 200 EM iterations. To account for variability in source-sink pairing, a bootstrap procedure was applied whereby, at each iteration, one FP sample was randomly associated with one sample from each environmental source collected at the same site. This resampling procedure was repeated 200 times per site. Prior to selecting these values, sensitivity analyses were conducted on a subset of the dataset using different numbers of EM iterations and bootstrap replicates to assess the stability of source contribution estimates. The analyses retained 200 EM iterations and 200 bootstrap replicates per site as the final parameter values, representing a compromise between robustness and computational efficiency.

Lastly, the effect of extrinsic and intrinsic factors on FP microbiota composition (H4) was investigated. Both extrinsic and intrinsic factors were integrated in a Multiple Regression on Distance Matrices **(MRM)** performed using the ecodist **R** package (Goslee and Urban 2007). In this MRM model, the Aitchinson distance matriw for FP microbiota was set as the response matrix, while the Bray-Curtis distances for diet composition, and Euclidean distances for sex, size, and genotype, were set as the explanatory matrices. All distance matrices were standardized prior to analysis to allow for a direct comparison of effect sizes. Statistical significance for the MRM models was detennined through permutation tests (9999 pennutations).

## 3. Results

### 3.1 Genotype calling and filtering

DNA libraries were successfully prepared and sequenced for 240 of the 252 sampled sea urchins. The median number of reads per sample was 278,429, with only a few individuals yielding fewer than 100,000 reads. Mean effective coverage was 59.4x. After the filtering steps, the final dataset consisted of 877 SNPs for 233 individuals (see Supplementary file) and was used to generate the host genotype distance matrix used to partially adress H4 (i.e. influence of intrinsic factor on FP microbiota).

### 3.2 Sequencing output

The Illumina MiSeq sequencing of the 16S rRNA gene (V4-VS region) yielded a total of73,066,196 reads, with a median of 102,904 reads per sample. Following processing with the DADA2 pipeline, a total of 26,608, 5,354, and 37,168 ASVs were identified for the FP, GUT and ENV datasets, respectively. After the filtering steps, 18,272 ASVs were retained for the FP dataset, 3,534 for the GUT dataset and 27,180 for the ENV dataset. Following rarefaction, the final datasets comprised 240 samples and 9,459 ASVs for FP, 179 samples and 2,276 ASVs for GUT, and 225 samples and 16,588 ASVs for ENV (see Supplementary file).

### 3.3 Distinctiveness in food pellet and gut tissue microbiofa

FP and GUT bacterial communities differed markedly in both diversity and composition. FP bacterial communities exhibited significantly higher taxonomic diversity than GUT communities (Shannon index; Wilcoxon signed-rank test,p < *2*.*2* x *10*^*−16*^; see Supplementary Fig. Sl).Multivariate dispersion differed significantly between the two gut structures (permutest on betadisper; *p* = *1 x 10*^−4^ justifying the use of a distance-based Welch MANOVA. Accordingly, community composition differed significantly between the two gut structures (distance-based Welch MANOVA, *p* < *1 x 10*^*−4*^), consistent with the differences observed in the identity and relative abundance of dominant taxa (Fig. 2a). FP communities presented a diverse structure, where *Psychromonas* was among the most abundant genus, accounting for approximately 25% of mean relative abundance across all FP samples, followed by members of the *Flavobacteriaceae* family (∼10%), the genus *Halioglobus* (∼5%) and *Moritella* (∼5%). In contrast, GUT communities were strongly dominated by *Candidatus Hepatoplasma* genus, which represented∼ 50% of the mean relative abundance across GUT samples, while the second and third most abundant genera, *Psychromonas* and *Flavobacteriaceae*,each accounting for less than 5% (Fig. 2a). The difference between FP and GUT bacterial communities was also evident when considering the full taxonomic assemblage (Fig. 2b). While FP microbiota displayed a high degree of uniqueness, with approximately 80% of detected genera exclusive to this compartment, GUT communities shared a substantial proportion of their taxa with FP (∼ 65%), representing an asymmetric pattern of differentiation between the two gut structures. The latter was even more pronounced when focusing on the core microbiota (see Supplementary Fig. S2): 51 genera were exclusive to FP samples, only two were shared between FP and GUT *(Psychromonas* and genera from the *Flavobacteriaceae* family), and a single genus *(Candidatus Hepatoplasma)* was unique to GUT samples.

**Fig. 2.**
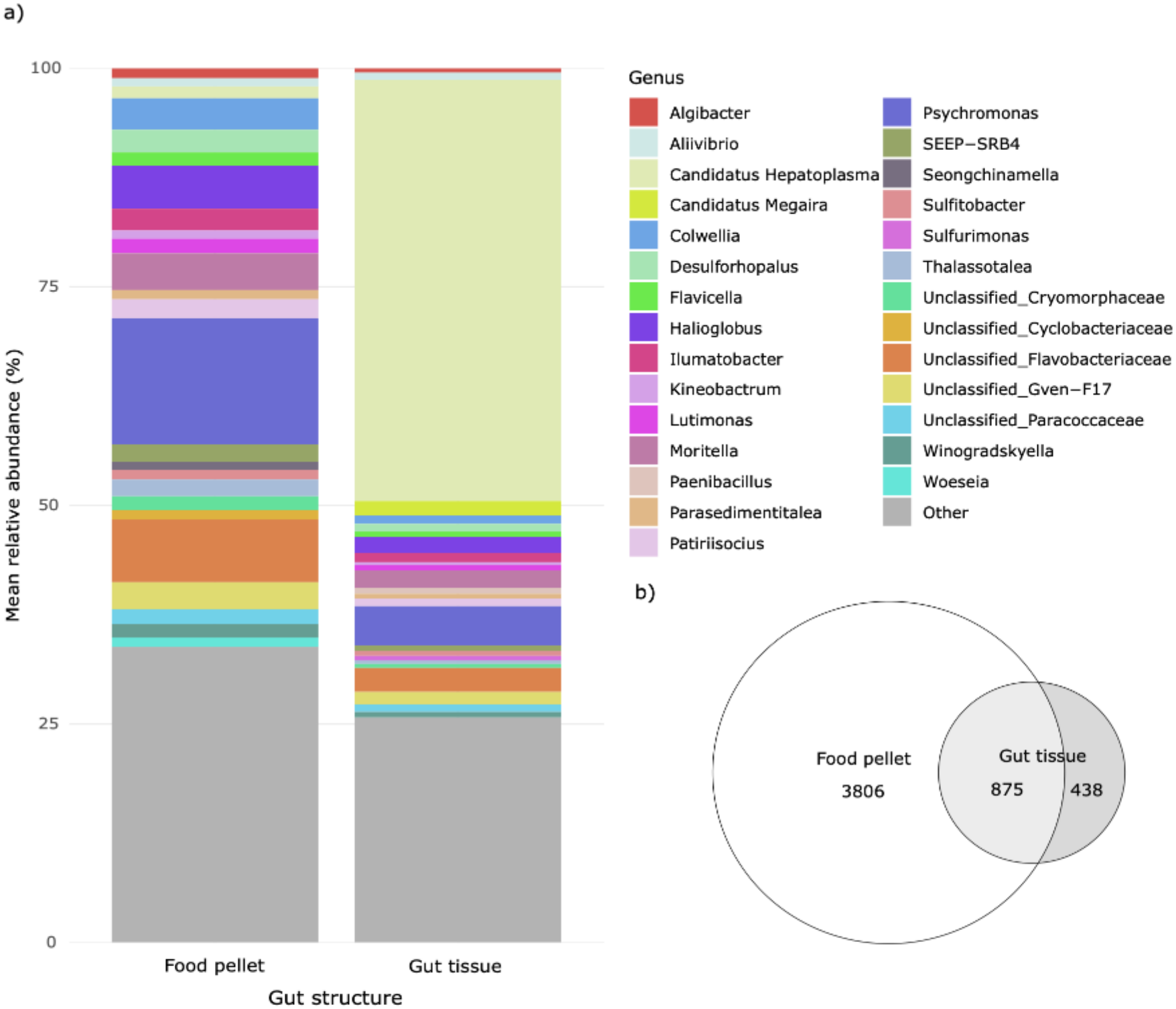
Comparative analyses of food pellet and gut epithelium microbiota. a) Bar plots showing the mean relative abundance of genera detected in each gut structure. Taxa not resolved to genus are reported at the lowest assigned rank (e.g., *“Unclassified_Flavobacteriaceae”)*. b) Venn diagram showing unique and shared genera across all samples of each structure. **Alt text:** Graphs and data on the microbiota of food pellet and gut tissue samples, with subfigures labelled a and b, illustrating relative taxonomic abundance and shared/unique genera between sample types.

### 3.4 Pattems of variation in food pellet microbiota

FP microbiota differed significantly among sites in both alpha diversity (Shannon index; Krnskal-Wallis test,p = *1.83 x*^*10*−*11*^; see Supplementary Fig. S3), and beta diversity (distance-based Welch MANOVA, *p* = *1 x 10*^*−4*^) (Fig 3a,b). Because multivariate dispersion also differed significantly among sites (permutest on betadisper; *p* =*1 x 10*^−4^), differences in community composition were assessed using a distance based Welch MANOVA. Site-level differences were particularly pronounced in sites 4, 5 and 6. However, substantial within-site dispersion of individuals was also observed across all sites: lmer analyses assessing the relative contributions of within-site (individual-level) and among-site variation in FP rnicrobiota dispersion revealed that the majority of variation was driven by inter-individual within sites (∼86%), whereas variation among sites accounted for a smaller proportion (∼14%).

**Fig. 3.**
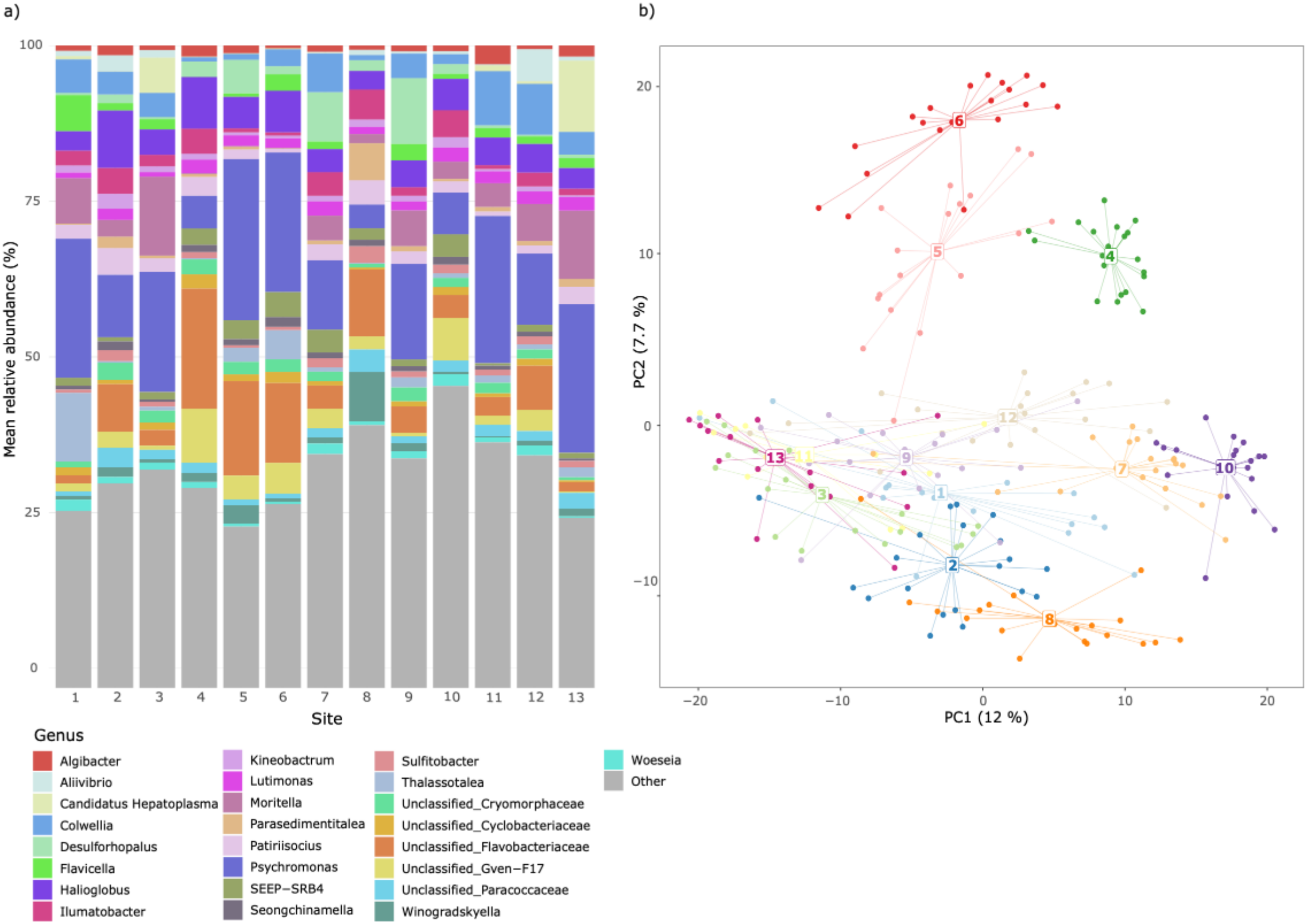
Spatial variability in food pellet-associated bacterial communities across the Western Antarctic Peninsula. a) Stacked bar plots showing the mean relative abundance of the 25 most abundant bacterial genera in food pellet samples at each site (Sites 1-13). Low abundance genera are grouped as “Other”; taxa not resolved to genus are reported at the lowest assigned rank (e.g., *“Unclassified_”)*. b) PCA ordination of food pellet bacterial community composition across sites. Each point represents one individual, colored by site; labeled squares indicate site centroids, with segments connecting individuals to their site centroid. **Alt text:** Graphs and data on food pellet-associated bacterial communities across sampling sites, with subfigures labelled a and b, illustrating relative taxonomic abundance by site and PCA ordination of community composition.

### 3.5 Environmental sources of food pellet microbiota

Alpha diversity ofFP microbiota differed significantly from that of sediment, water and macroalgae (Shannon diversity index, KW: *p* < *2*.*2 x 10*^−16^ for all comparisons; see Supplementary Fig. S4). As multivariate dispersion also differed significantly among those sample types (permutest on betadisper; *p* = *1 x 10*^*−4*^), a distance-based Welch MANOVA was used to examine beta-diversity differences. FP microbiota composition was significantly distinct from that of all other sample types (distance-based Welch MANOVA; *p* = *0*.*001* for all comparisons; see Supplementary Fig. S5), while showing a partial overlap with sediment communities as supported by the PCA ordination (Fig 4a) and by the Venn diagram summarizing shared and unique bacterial genera across sample types (Fig. 4b). FP microbiota was however largely distinct, with 67.8% of genera being unique to this sample. Among the shared taxa, 13.0% ofFP genera were shared exclusively with sediment, compared with 5.2% with algae and 0.7% with sea water.

**Fig. 4.**
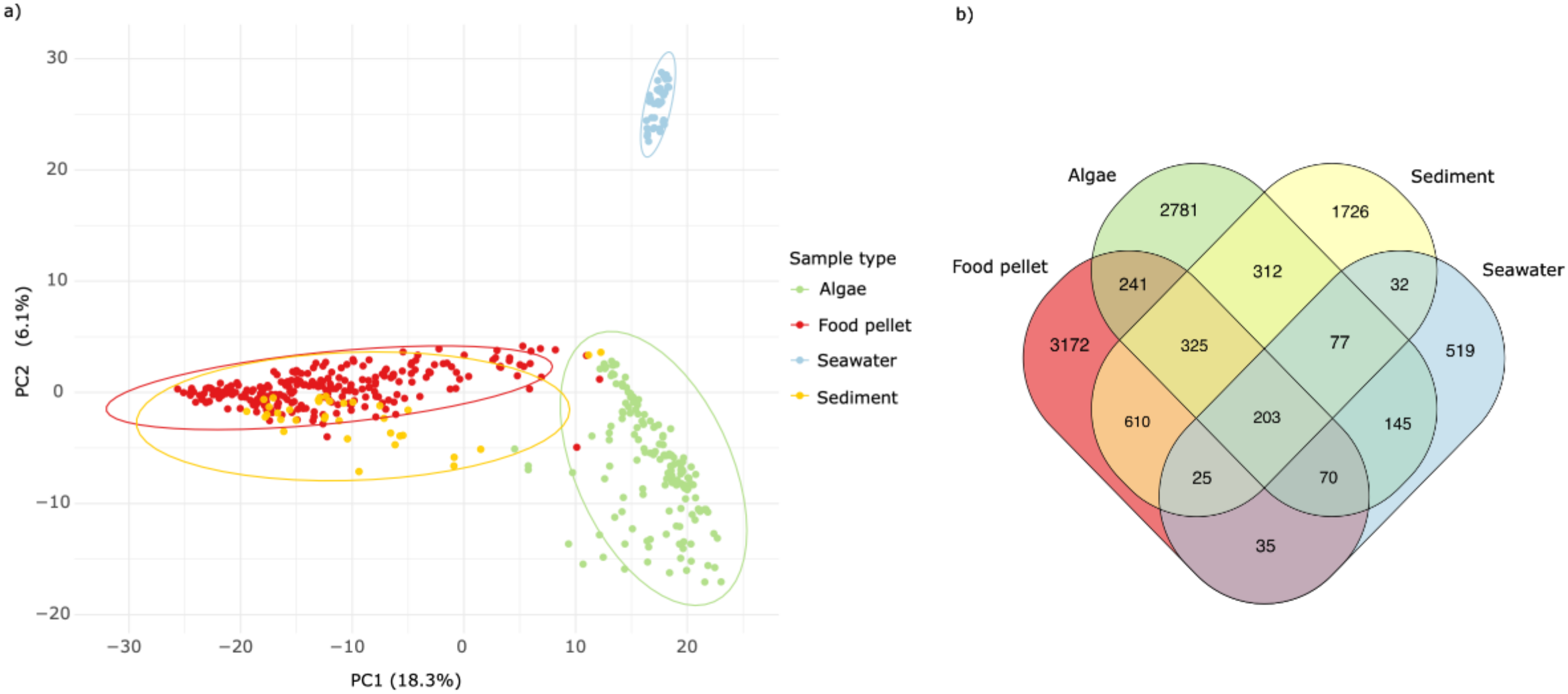
Beta diversity and taxonomic overlap among environmental source pools and food pellet microbiota. a) PCA ordination of bacterial community compostion across sample types (food pellets, algae, sediment, and seawater). Each point represents one sample; colors denote sample type. Ellipses indicate the 95% confidence interval around group centroids. b) Venn diagram showing the number of shared and unique bacterial genera among algae, sediment, seawater, it samples. **Alt text** : Graphsand data on beta diversity and taxonomic overlap between food pellets and environmental sources, with subfigures labelled a and b, illustrating community composition and genus overlap across sample types.

To further quantify the potential contribution of surrounding environmental microbial communities to FP microbiota composition, FEAST source-tracking analyses were used (Fig. 5). Across sites, sediment consistently represented the main identified environmental source, with a median contribution of approximately 30-40% to FP microbiota. In contrast, algae and seawater contributed only marginally, each accounting for a small proportion of the FP microbiota (generally< 10%). A substantial fraction of the FP microbiota was assigned to the “Unknown” source category, representing the largest overall contribution across sites (∼55-65%).

**Fig. 5.**
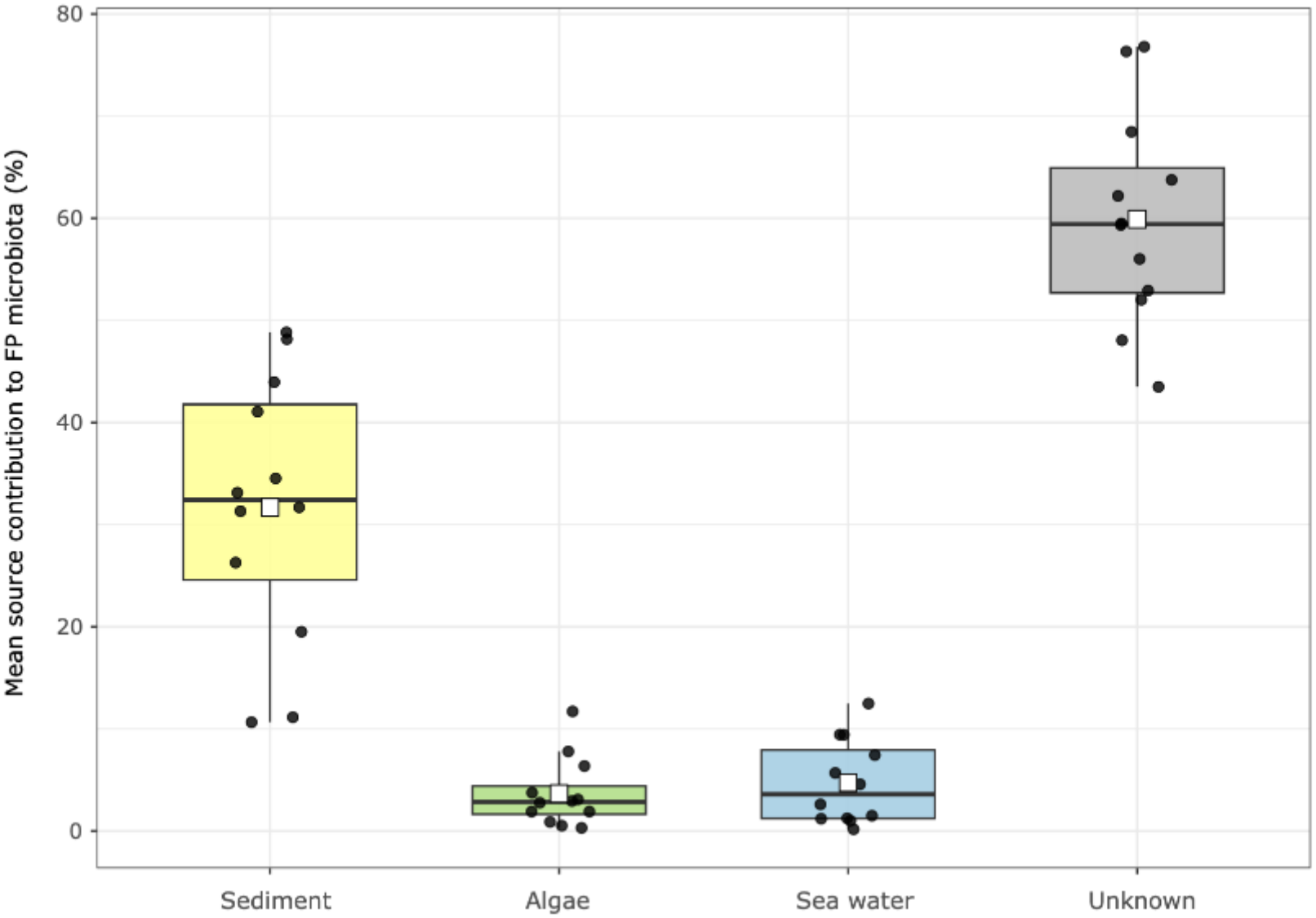
Estimated contribution of environmental source pools to food pellet microbiota. Boxplots show the distribution of mean source proportions assigned by FEAST to each potential source (sediment, algae, seawater) and the unassigned fraction (‘‘unknown”). Points represent site-level estimates. **Alt text:** Boxplots showing estimated source contributions to food pellet microbiota,,vith sediment, algae, seawater, and an unassigned fraction compared, sho,ving sediment and unknown sources as the largest contributors.

### 3.6 Drivers of food pellet microbiota: extrinsic versus intrinsic factors

Dietary alpha diversity showed a significant association with FP microbiota diversity (Mantel test; *r* = *0*.*323,p* = 1 x 10^−4^). Incontrast, host genotype was not associated with FP microbiota alpha diversity (Mantel test; *r* = −0.01, *p* = 0.60). Similarly, neither sex nor body size significantly affected alpha diversity, as assessed by linear mixed-effects models (sex: *p* = 0.88, size: *p* = 0.64).

MRM analyses revealed that FP microbiota dissimilarity was primarily and positively associated with dietary dissimilarity (P = 0.37, *p* < 0.001; Fig. 6). In addition, body size showed significant positive partial associations with FP microbiota dissimilarity (P= 0.088,p < 0.001; Fig. 6), whereas sex and genotype did not show a significant independent effect *(p* = 0.17 and 0.23, respectively; Fig. 6). Overall, the full model explained approximately 16% of the variation in FP microbiota composition (R^2^ = 0.157,p < 0.001).

**Fig. 6.**
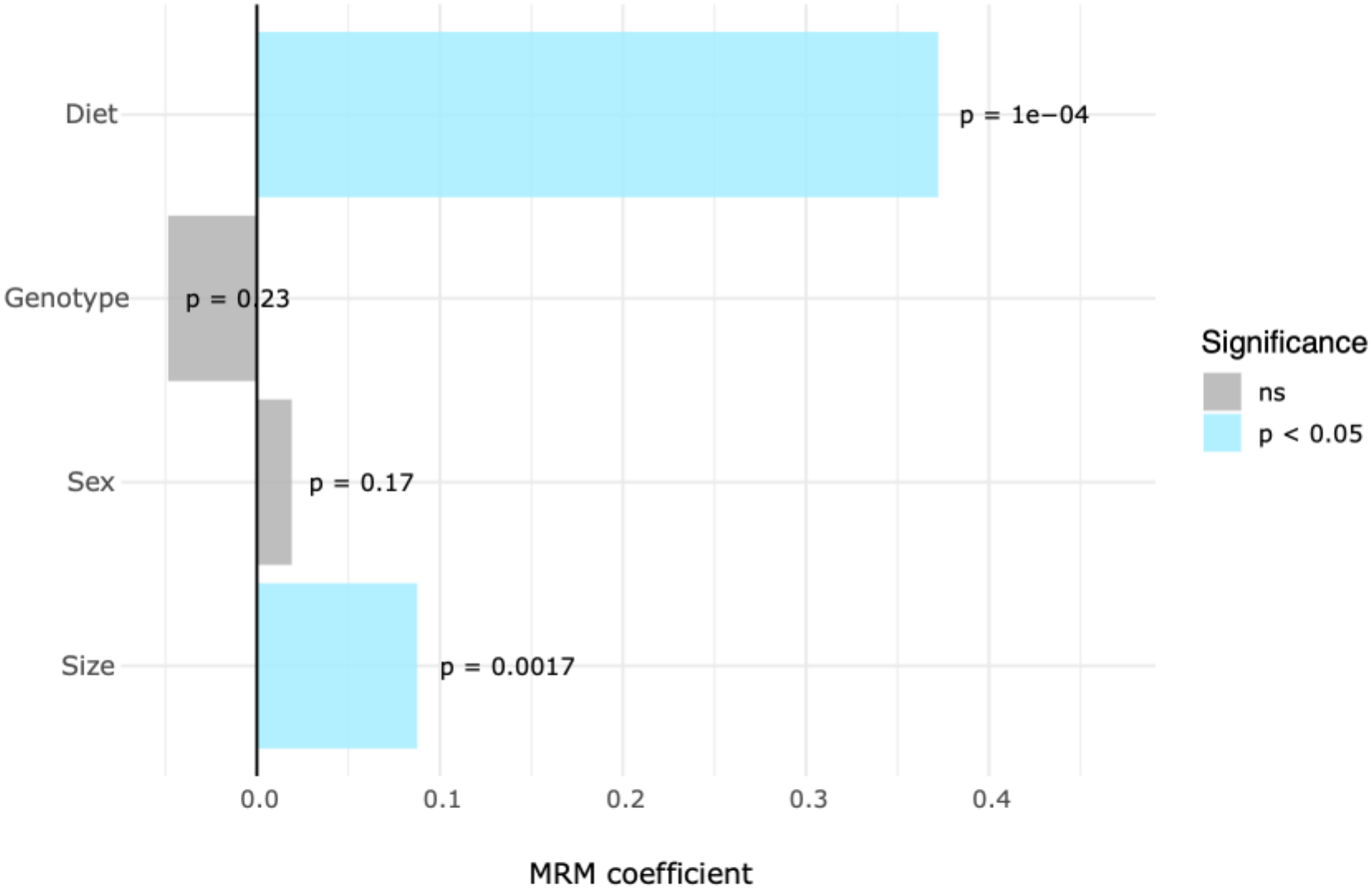
Multiple regression on distance matrices (MRM) identifying predictors of food pellet microbiota dissimilarity. Horizontal bars show the standardized regression coefficients estimated by the MRM, describing how differences in host-related traits, genotype and diet between pairs of individuals are associated with differences in food pellet bacterial community composition. The reported *p* value corresponds to the permutation test for the overall MRM model. **Alt text:** Bar chart showing regression coefficients for predictors of food pellet microbiota dissimilarity, with diet and size significantly associated and genotype and sex not significant.

## 4. Discussion

### Distinct bacterial communities in food pellets and gut tissue with contrasting functional potential

Food pellet and gut tissue microbiota in *Sterechinus neumayeri* were markedly distinct, both in diversity and community composition. Food pellet-associated communities exhibited substantially higher diversity, uniqueness, and compositional complexity, whereas gut tissues-associated communities were characterized by an near-monodominance; altogether pointing to a strong compartmental specificity of food pellet microbiota. Notably, gut tissue samples yielded substantially lower bacterial read numbers compared to food pellet samples. A similar pattern was reported by Bengtsson *et al*. (2025) who obtained poor PCR amplification results from intestinal tissue compared to fecal pellet samples, potentially suggesting that gut tissue devoid of luminal content may harbor relatively low bacterial abundance.

Within food pellet-associated communities, the taxonomic composition reflects a functional profile strongly oriented toward the degradation and transformation of dietary organic matter. The prevalence of *Psychromonas* and members of the *Flavobacteriaceae* mirrors patterns reported in temperate and tropical sea urchins (Hakim *et al*. 2019, Green *et al*. 2021, Haditomo *et al*. 2021, Park *et al*. 2023, Bengtsson *et al*. 2025), and both groups include taxa capable of degrading complex algal polymers. *Psychromonas* is a cold-adapted and halophilic genus frequently detected on living and degraded macroalgae seaweeds, that can hydrolyze complex carbohydrates (Hakim *et al*. 2019, Lozada *et al*. 2023, Syukur *et al*. 2024) and has been proposed as a nutritional bacterial genus in macroalgae-feeding sea urchins (Hakim *et al*. 2019, Bengtsson *et al*. 2025). Similarly, members of the *Flm1obacteriaceae* occur widely in coastal bacterioplankton (Teeling *et al*. 2012, Gobet *et al*. 2018), and are well-known degraders of algal polysaccharides such as alginate, a major component of brown seaweeds (Hakim *et al*. 2019). Beyond these dominant taxa, several recurrent but lower-abundance genera further reinforce the digestion-oriented profile of food pellet communities. *Halioglobus*, frequently detected in coastal sediments and seawater, has been reported in the gut microbiota of diverse marine organisms, where it has been associated with amino acid metabolism and carbon, nitrogen, and sulfur cycling (Alder *et al*. 2023, Menabit *et al*. 2025, Shan *et al*. 2025, Wei *et al*. 2025). Likewise, *Moritella* is widely distributed across marine hosts such as Antarctic clams, salmon, and mussels - suggesting a conserved association with gut systems, potentially linked to organic matter processing (Dehler *et al*. 2017, Li *et al*. 2022, Gonzalez-Aravena *et al*. 2024). Additionally, *Colwellia* is known for degrading polysaccharides such as agar and carrageenan (Christiansen *et al*. 2020). Collectively, the recurrent detection oftaxa with documented capacities for polysaccharidedegradation, organic matter processing, and nutrient transformation indicates that food pellet associated communities in sea urchins are not merely taxonomically diverse, but functionally enriched in metabolic traits that may contribute to host digestion, as suggested by Hakim *et al*. (2016).

In sharp contrast to the polymer degradation-oriented food pellet-associated communities, gut tissue microbiota was overwhelmingly dominated by a single genus, *Candidatus Hepatoplasma*. The consistent dominance of this genus across individuals indicates that this genus represents a permanent component ot its microbiota, while its near-monodominance may suggest a more specialized host-associated community than that associated with food pellet (Hakim *et al*. 2016). Its maintenance may involve horizontal transmission among synoptic conspecifics (i.e. individuals sharing the same environment) or directly through the environment, as previously suggested by Wang et al. (2007). Rather than participating primarily in the breakdown of complex dietary polymers, gut tissue-associated bacteria were proposed to be more closely involved in nutrient assimilation and host immune system processes in other invertebrate organisms, i.e. isopodes and shrimps (Aube *et al*. 2022, Kawato *et al*. 2024). On this regard, *Candidatus Hepatoplasma* might be a good candidate to support the host with these functions. Indeed, the family *Hepatoplasmataceae*, whose *Candidatus Hepatoplasma* belongs, is specialized in the utilization of small, already degraded compounds, and is suggested to bear a role in degradation of pre-digested substrates (Aube *et al*. 2022). Additionally, this family has been reported to display adhesion-related domains and immune-related genes supporting a potential host-associated nauire and a potentially defensive function (Aubé *et al*. 2022, Kawato *et al*. 2024).

Furthermore, *Candidatus Hepatoplasma* has been previously described to dominate the gut microbiota of marine and freshwater organisms (e.g. amphipods, ophiuroids, shrimps, and crabs) living in nutrient-limited or extreme environments such as hadal zones and deep-sea hydrothermal vents, suggesting a potential role with host persistence under nutritional stress (Cheng *et al*. 2019, Dong *et al*. 2021, Aubé *et al*. 2022, Liu *et al*. 2023). Although, it has already been described in association with tropical sea urchin species such as *Lytechinus variegatus* and *Tripneustes ventricosus*, it typically occured at lower relative abundances compared to those recorded in this study (2-15%). Thus, the near-monodominanceof *Candidatus Hepatoplasma* in S. *neumayeri* may represents an extreme configuration, similar to the one reported in marine species inhabiting nutrient limited environments which can link with the pronounced seasonal food limitation imposed by winter sea-ice cover typical of Antarctica (Michel *et al*. 2019, Rossi *et al*. 2019, Cardona *et al*. 2021).

### Inter-individual variability in food pellet microbiota is determined by external sources and ecological drivers

Food pellet microbiota composition showed substantial variability across spatial scales, but this variation was dominated by differences among individuals within sites rather than by differences among sites. This pattern suggests that, although spatial context likely influences the bacterial communities available locally, the processes shaping food pellet-associated microbiota may operate primarily at the individual rather than the broader site scale. Such an observation is consistent with a framework in which microbiota composition results from the interaction between locally structured environmental source pools and finer-scale drivers acting within the host.

From this perspective, variation in food pellet microbiota may indeed partly originate from differences in the environmental bacterial communities locally available for incorporation into food pellets. The taxonomic composition of food pellet-associated communities support this interpretation, as these microbiota appeared largely environmentally derived rather than composed of strictly host-specific symbionts. Food pellets were dominated by bacterial genera commonly found in marine environments, many of which have also been reported from the guts of other marine species (De Ridder and Foret 2001, Hakim *et al*. 2016, Bengtsson *et al*. 2025). Our analyses further supported this view, and revealed a relatively strong similarity and contribution of sediment microbiota to food pellet-associated communities, whereas contributions from seawater and living macroalgae were minimal. This result is ecologically coherent with the benthic lifestyle of S. *neumayeri*. It is opportunistic and can feed mainly on sediment (with it load of detrital particles) as observed in the Drake Passage, Bransfield Strait and Weddell Sea (see Michel *et al*. 2016). By therefore remaining in persistent contact with sediments while scraping and ingesting food, it likely incorporates sediment-associated bacteria into its food pellets. A similar role of sediment as a microbial source has been reported in other sea urchins. For instance, dominance of sediment-associated taxa was observed in *Abatus agassizii* gut content, consistent with its dietary patterns (Schwob *et al*. 2020), as well as in Caribbean sea urchins, interpreted as evidence of microbial recruitment from benthic habitats (Rodriguez-Barreras *et al*. 2021). Accordingly, neutral assembly models have suggested dispersal from surrounding environments - including sediments - into the gut microbiota of reef-associated sea urchins (Park *et al*. 2023).

However, sediment did not fully explain food pellet microbiota composition. A susbtantial fraction of the food pellet microbiota remained unassigned to the sampled environmental sources, and Venn diagram analyses likewise revealed that many genera detected in food pellets were not shared with sediment, macroalgae, or seawater. Several non-exclusive explanations may account for this. First, the contribution of sediment to food pellet microbiota varied markedly among sites, likely reflecting the pronounced spatial heterogeneity of substrate types and sediment microbial communities along the Western Antarctic Peninsula. This heterogeneity was also evident within sites in our study, which may have limited the representativeness of the sediment samples collected at each site. This could partly explain why sampled source pools did account for about 40% of the diversity observed in food pellet-associated communities. Second, it could as well be that additional environmental reservoirs were not captured in the present sampling. One probable unsampled source is the ingested diet itself (Bengtsson *et al*. 2025). Several studies have suggested that bacteria detected in sea urchin guts include opportunistic degraders associated with living or degraded macroalgae, which may enter the digestive tract together with ingested food (De Ridder and Foret 2001, Park *et al*. 2023, Bengtsson *et al*. 2025). Although sampled living macroalgae contributed little in our analyses, unsampled degraded algal material, together with its associated microbiota, may represent an important source pool. More broadly, because S. *neumayeri* consumes a wide range of other food items, including diatoms and small marine invertebrates, bacteria associated with these resources may be co-ingested and incorporated into food pellets.

Yet, source tracking cannot account for the fact that microbial communities are not merely passive reflections of their environmental sources. Once ingested, bacterial communities enter the digestive environment in which they may be further filtered and reshaped. In sea urchins, microbial composition is known to change along the digestive tract; for example, bacterial communities differ significantly between the pharynx and gut of *Mesocentrotus nudus*, with pharyngeal communities more closely resembling surrounding environmental microbiota (Hakim *et al*. 2019, Park *et al*. 2023). Such compartmental differentiation may result from gut specific physicochemical conditions, including reduced oxygen concentrations and exposure to digestive enzymes, which can selectively filter ingested bacteria (Park *et al*. 2023). It may also reflect the action of broader intrinsic and extrinsic factors that continue to shape the microbiota composition once inside the host (Zheng *et al*. 2024), consistent with the strong role of individual-scale processes in structuring food pellet microbiota variability.

Among these finer-scale drivers, diet emerged as the strongest factor structuring food pellet microbiota composition, therefore not only acting as a potential source of bacterial input through ingested material, but also as a major ecological filter once bacteria enter the digestive tract. This finding aligns with the broader literature, in which diet is widely recognized as a primary determinant of gut microbiota structure across ecosystems (Pascoe *et al*. 2017, Zheng *et al*. 2024). In sea urchins maintained under controlled conditions, differences in algal composition significantly influenced gut microbial communities in *Mesocentrotus nudus* (Park *et al*. 2023), variation in food type and availability altered gut microbiota in *Strongylocentrotus droebachiensis* (Bengtsson *et al*. 2025), and similar shifts were observed in individuals fed with specific macroalgae (Haditomo *et al*. 2021). Because dietary diversity and composition differed among the sameS. *neumayeri* individuals analyzed here (Bayat *et al*. 2026), this variation likely contributed directly to the strong inter-individual differences observed in food pellet microbiota composition. Individuals consuming more diverse or distinct food resources would be expected not only to introduce different bacterial taxa into the digestive tract, but also to favor the persistence of bacteria specialized in degrading different substrates (Zheng *et al*. 2024). Host size also significantly influenced food pellet microbiota composition. This effect may, however, be indirect and mediated through diet, as Bayat *et al*. (2026) reported differences in dietary diversity among sea urchins of different sizes. Larger and smaller individuals may exploit distinct food resources, or ingest different proportions of algal, sedimentary, or animal material, thereby influencing which bacteria will be recruited and persistent into food pellets. In this sense, the effect of size on microbiota composition likely reflect ecological differences among individuals more than intrinsic physiological differences.

By contrast, other host-related factors, namely genotype and sex, did not influence food pellet microbiota composition. No population structure was detected across the thirteen sampled sites (data not shown) and no correlation was found between genomic distance and bacterial community dissimilarity. Similar results were reported in the Cape sea urchin *Parechinus angulosus*, in which neither population structure nor host genotype significantly shaped gut microbial assemblages (Redelinghuys *et al*. 2025). In our study, the lack of a genotype effect is consistent with the transient and environmentally recruited nature of food pellet microbiota. Rather than representing tightly co-evolved symbionts, these communities likely assemble opportunistically from available environmental and dietary pools and function primarily in substrate degradation within the food pellet matrix. Likewise, the absence of sex-related differences may also be linked to diet. Bayat *et al*. (2026) found no compositional differences between males and females, as individuals largely consumed the same food items, primarily diatoms and macroalgae, during the Antarctic summer. This dietary homogeneity between sexes may therefore have contributed to the similarity of food pellet microbiota within sites. Finally, it is worth nothing that stochastic processes may further amplify the inter-individual differences observed, consistent with their recognized importance in host microbiomes, such as echinoderms and gasteropods (Zheng *et al*. 2024, Yuan *et al*. 2025).

### Food pellet microbiota: a transient structure supporting host plasticity and acclimation?

Host acclimation to environmental variability can occur not only through intrinsic physiological plasticity but also through shifts in associated microbial communities (Voolstra and Ziegler 2020, Pinnow *et al*. 2023). Indeed, because microbial assemblages can reorganize on timescales far shorter than host genetic adaptation, gut microbiota have been increasingly recognized as potential mediators of ecological plasticity (Voolstra and Ziegler 2020, Zheng *et al*. 2024, Schwob *et al*. 2025).

In this regard, the environmentally derived and transient nature of food pellet microbiota may represent a mechanism of host acclimation by enhancing trophic and digestive plasticity. Such a strategy may already confer an adaptive advantage in Antarctic ecosystems characterized by strong and predictable seasonality in food availability. The pronounced seasonal shifts in primary production and detrital input along the Western Antarctic Peninsula impose recurrent fluctuations in resource quality and quantity (Clarke 1988, Calizza *et al*. 2018, Caputi *et al*. 2020, Conroy *et al*. 2023). By incorporating environmentally derived microbial communities associated with the ingested substrates, *Sterechinus neumayeri* may effectively match its digestive capabilities to the prevailing trophic landscape without requiring long-term co-evolved symbionts. In this sense, the food pellet may function as a flexible digestive bioreactor, continuously reassembled according to dietary and environmental inputs. The structural properties of the food pellet further reinforce this interpretation, where this stable microenvirorunent may in turn sustain degradation processes and the production of organic acids for the host, even when external environmental parameters fluctuate.

In the context of ongoing and future ecological shifts along the Western Antarctic Peninsula - including altered sea-ice and ecosystems dynamics, and habitat restructuring - this transient yet responsive digestive configuration may therefore constitute a non-negligible advantage. However, because these communities are largely derived from environmental reservoirs, they remain highly sensitive to climate-driven changes affecting free-living microbial diversity and assemblages (Tonelli *et al*. 2021, Wang *et al*. 2021). Such shifts may indirectly influence digestive processes in S. *neumayeri* by altering the microbial source pools on which food pellet-associated communities rely. Consequently, predicting their response to future environmental change remains challenging, as perturbations may simultaneously affect microbial sources, host diet, and community assembly dynamics. In contrast, the near-monodominance of *Candidatus Hepatoplasma* within gut epithelium-associated communities suggests the presence of a more specialized microbial fraction that may buffer environmental variability. This interpretation is especially compelling given that *Candidatus Hepatoplasma* has been reported as quasi-dominant in specimens inhabiting extreme environments. Altough its potential beneficial role to the sea urchin, together with its resilience to temperature fluctuations and broader environmental change, remains to be determinated, such an epithelial association may provide physiological continuity as food pellet microbiota fluctuate. Together, the coexistence of a dynamic, environmentally responsive digestive consortium and a persistent epithelial symbiont may suggest a dual microbial strategy supporting both flexibility and stability in a rapidly changing Antarctic ecosystem.

## Acknowledgements

This research was funded by the Belgian Science Policy Office (BELSPO) through the BRAIN-be 2.0 project TANGO (https://www.belspo.be/belspo/brain2-be/projects/TANGO_en.pdf, contract nr. B2/212/P1/TANGO). CM is a F.R.S-FNRS post-doctoral researcher. The authors are grateful to the RV Australis crew and the whole TANGO personnel for the precious help during sampling and project implementation. The authors also thank Angelina Eichsteller and Pedro Martinez Arbizu in Senckenberg am Meer (Wilhelmshaven, Germany) for the learning and generation of RAD sequencing data.

## Data availability

According to guidelines from both the Antarctic Treaty and the study’s main funding source (BELSPO), all data underlying this article are openly accessible. The l 6S gene sequence data generated and analyzed in this study have been deposited in the NCBI Sequences Read Archive (SRA, https://www.ncbi.nlm.nih.gov/sra) and will be publicly available upon the acceptance of the manuscript. Amplicon Sequence Variants (ASVs) and taxonomy table are provided in the online supplementary material 2. Single-Nucleotide Polymorphisms (SNPs) table is provided in the online supplementary material 3.

## References

Adair KL, Douglas AE. Making a microbiome: the many determinants of host-associated microbial community composition. Current Opinion in Mi.crobiology 2017;35:23–9. 10.1016/j.mib.2016.11.002.

Aitchison J, Barcelo-Vidal C, Martm-Fernandez JA et al. Logratio Analysis and Compositional Distance. 2000.

Akter S, Wos-Oxley ML, Catalano SR et al. Host Species and Environment Shape the Gut Microbiota of Cohabiting Marine Bivalves. Microb Ecol 2023;86(3):1755–72. 10.1007/s00248-023-02192-z.

Alberdi A, Razgour O, Aizpurua O et al. DNA metabarcoding and spatial modelling link diet diversification with distribution homogeneity in European bats. Nat Commun 2020;11(1):1154. 10.1038/s4l467-020-14961-2.

Aubé J, Cambon-Bonavita MA, Velo-Suárez Let al. A novel and dual digestive symbiosis scales up the nutrition and immune system of the holobiont Rimicaris exoculata. Microbiome 2022;10(1):189. 10.1186/s40168-022-01380-2.

Avila Santos AP, Kabiru Nata’ala M, Kasmanas JC et al. The AnimalAssociatedMetagenomeDB reveals a bias towards livestock and developed countries and blind spots in functional-potential studies of animal associated microbiomes. Anim Microbiome 2023;5(1):48. 10.1186/s42523-023-00267-3.

Baldassarre L, Ying H, Reitzel AM et al. Microbiota mediated plasticity promotes thermal adaptation in the sea anemone Nematostella vectensis. Nat Commun 2022;13(1):3804. 10.1038/s41467-022-31350-z.

Bang C, Dagan T, Deines P et al. Metaorganisms in extreme environments: do microbes play a role in organismal adaptation? Zoology 2018;127:1–19. 10.1016/j.zool.2018.02.004.

Bayat M, Lilli G, George IF et al. Realized dietary specialization in an Antarctic keystone species, the sea urchin Sterechinus neumayeri. Mar Biol 2026;173(5):77. 10.1007/s00227-026-04826-5.

Becker PT, Samadi S, Zbinden M et al. First Insights into the Gut Microjlora Associated with an Echinoidfrom Wood Falls Em1ironments. 2009.

Bengtsson MM, Helgesen M, Wang H et al. Sea urchin intestinal bacterial communities depend on seaweed diet and contain nitrogen-fixing symbionts. FEMS Microbiology Ecology 2025;101(2):fiaf006. 10.1093/femsec/fiaf006.

Branco PC, Pressinotti LN, Borges JCS et al. Cellular biomarkers to elucidate global warming effects on Antarctic sea urchin Sterechinus neumayeri. Polar Biol 2012;35(2):221–9. 10.1007/s00300-011-1063-5.

Brothers CJ, Van Der Pol WJ, Morrow CD et al. Ocean warming alters predicted microbiome functionality in a common sea urchin. Proc R Soc B 2018;285(1881):20180340. 10.1098/rspb.2018.0340.

Bushnell B. BBMap: A fast, accurate, splice-aware aligner. Lawrence Berkeley National Laboratory, Berkeley, CA, 2014.

Byrne M, Ho MA, Koleits L et al. Vulnerability of the calcifying larval stage of the Antarctic sea urchin Sterechinus neumayeri to near-future ocean acidification and warming. Global Change Biology 2013;19(7):2264–75. 10.1111/gcb.12190.

Calizza E, Careddu G, Caputi SS et al. Time- and depth-wise trophic niche shias in Antarctic benthos. PLOS ONE 2018;13(3):eO194796. 10.1371/journal.pone.0194796.

Callahan BJ, McMurdie PJ, Rosen MJ et al. DADA2: High resolution sample inference from Illumina amplicon data. Nat Methods 2016;13(7):581–3. 10.1038/nmeth.3869.

Caputi SS, Careddu G, Calizza E et al. Seasonal Food Web Dynamics in the Antarctic Benthos of Tethys Bay (Ross Sea): Implications for Biodiversity Persistence Under Different Seasonal Sea-Ice Coverage. Front Mar Sci 2020;7:594454. 10.3389/fmars.2020.594454.

Cardona L, Lloret-Lloret E, Moles J et al. Latitudinal changes in the trophic structure of benthic coastal food webs along the Antarctic Peninsula. Marine Environmental Research 2021;167:105290. 10.1016/j.marenvres.2021.105290.

Catchen J, Hohenlohe PA, Bassham Set al. Stacks: an analysis tool set for population genomics. Molecular Ecology 2013;22(11):3124–40. 10.1111/mec.12354.

Cheng X yu, Wang Y, Li J yuan et al. Comparative analysis of the gut microbial communities between two dominant amphipods from the Challenger Deep, Mariana Trench. Deep Sea Research Part I: Oceanographic Research Papers 2019;151:103081. 10.1016/j.dsr.2019.103081.

Christiansen L, Pathiraja D, Bech PK et al. A Multifunctional Polysaccharide Utilization Gene Cluster in Colwellia echini Encodes Enzymes for the Complete Degradation of κ-Carrageenan, ι-Carrageenan, and Hybridβ/κ-Carrageenan. mSphere 2020;5(1):e00792–19. 10.1128/mSphere.00792-19.

Chuvochina M, Gerken J, Frentrup M, Sandikci Y, Goldmann R, Freese HM, Göker M, Sikorski J, Yarza P, Quast C, Peplies J, Glockner FO, Reimer LC. SILVA in 2026: a global core biodata resource for rRNA within the DSMZ digital diversity. Nucleic Acids Res 2026:gkafl247.

Clark MS, Hoffman JI, Peck LS et al. Multi-omics for studying and understanding polar life. Nat Commun 2023;14(1):7451. 10.1038/s41467-023-43209-y.

Clarke A. Seasonality in the antarctic marine environment. Comparative Biochemistry and Physiology Part B: Comparative Biochemistry 1988;90(3):461–73. 10.1016/0305-0491(88)90285-4.

Cleary DFR, Swierts T, Coelho FJRC et al. The sponge microbiome within the greater coral reef microbial metacommunity. Nat Commun 2019;10(1):1644. 10.1038/s41467-019-09537-8.

Conroy J, Steinberg D, Thomas M et al. Seasonal and interannual changes in a coastal Antarctic zooplankton community. Mar Ecol Prag Ser 2023;706:17–32. 10.3354/mepsl4256.

Constable AJ, Melbourne-Thomas J, Corney SP et al. Climate change and Southern Ocean ecosystems I: how changes in physical habitats directly affect marine biota. Global Change Biology 2014;20(10):3004–25. https://doi.org/10.111l/gcb.12623.

Danis B, Amenábar Cristi M, Bombosch A, Brusselman A, Buydens M, Delille B, Dogniez M, Katz L, Moreau C, Pasotti F, Robert H, Wallis B (2023) Report of the TANGO! expedition to the West Antarctic Peninsula. doi: 10.5281/zenodo.8013722

Danis B, Bayat M, Brnsselman A, Coerper A, De Borger E, Delille B, Dogniez M, Katz L, Moreau C, Reade A, Robert H, Terrana L, Voisin A, Wallis B (2024) Report of the TANGO2 expedition to the West Antarctic Peninsula. doi: 10.5281/zenodo.11653689

Davis NM, Proctor DM, Holmes SP et al. Simple statistical identification and removal of contaminant sequences in marker-gene and metagenomics data. Microbiome 2018;6(1):226. 10.1186/s40168-0l8-0605-2.

De Ridder C, Foret TW. Non-parasitic symbiosis between echinoderms and bacteria. In: Echinoderm Studies. M. Jangoux & J.M. Lawrence, Rotterdam: Balkema, 2001, 6. 111–69.

Dehler CE, Secombes CJ, Martin SAM. Environmental and physiological factors shape the gut microbiota of Atlantic salmon parr (Salmo salar L.). Aquaculture 2017;467:149–57. 10.1016/j.aquaculture.2016.07.017.

Detree C, Navarro JM, Figueroa A et al. Acclimation of the Antarctic sea urchin Sterechinus neumayeri to wanner temperatures involves a modulation of cellular machinery. Marine Environmental Research 2023;188:105979. 10.1016/j.marenvres.2023.105979.

Doney SC, Ruckelshaus M, Emmett Duffy J et al. Climate Change Impacts on Marine Ecosystems. Annu Rev Mar Sci 2012;4(1):11–37. 10.1146/annurev-marine-041911-111611.

Dong Y, Li Y, He Pet al. Gut Microbial Composition and Diversity in Four Ophiuroid Species: Divergence Between Suspension Feeder and Scavenger and Their Symbiotic Microbes. Front Microbial 2021;12:645070. 10.3389/fmicb.2021.645070.

Dusa A. venn: Draw Venn Diagrams. R package version 1.12. 2024. Available at: https://CRAN.Rproject.org/package=venn.

Fontaine SS, Kohl KD. Optimal integration between host physiology and functions of the gut microbiome. Phil Trans R Soc B 2020;375(1808):20190594. 10.1098/rstb.2019.0594.

Galloway A, Schram J, Lowe A et al. Trophic stability and change across a sea ice cover gradient on the western Antarctic Peninsula. Mar Ecol Prag Ser 2024;735:43–61. 10.3354/mepsl4575.

Gloor GB, Macklaim JM, Pawlowsky-Glahn V et al. Microbiome Datasets Are Compositional: And This Is Not Optional. Front Microbiol 2017;8:2224. 10.3389/fmicb.2017.02224.

Gobet A, Mest L, Perennou M et al. Seasonal and algal diet-driven patterns of the digestive microbiota of the European abalone Haliotis tuberculata, a generalist marine herbivore. Microbiome 2018;6(1):60. 10.1186/s40168-018-0430-7.

González-Aravena M, Perrois G, Font A et al. Microbiome profile of the Antarctic clam Laternula elliptica. Bra: J Microbiol 2024;55(1):487–97. 10.1007/s42770-023-01200-l.

Goslee SC, Urban DL. The ecodist Package for Dissimilarity-based Analysis of Ecological Data. Journal of Statistical Sofflvare 2007;22:1–19. 10.18637/jss.v022.i07.

Gould AL, Zhang V, Lamberti L et al. Microbiome interactions shape host fitness. Proc Natl Acad Sci USA 2018;115(5 l). 10.1073/pnas.1809349115.

Green GBH, Hakinl JA, Chen JW et al. The Gut Microbiota of Naturally Occurring and Laboratory Aquaculture Lytechinus variegatus Revealed Differences in the Community Composition, Taxonomic Co Occurrence, and Predicted Functional Attributes. Applied Microbiology 2021;1(2):201–24. 10.3390/applmicrobioll020016.

Griffiths HJ, Curnnlings VJ, Van De Putte A et al. Antarctic benthic ecological change. Nat Rev Earth Environ 2024;5(9):645ߝ64. 10.1038/s43017-024-00583-5.

Haditomo AHC, Yonezawa M, Yu J et al. The Structure and Function of Gut Microbiomes of Two Species of Sea Urchins, Mesocentrotus nudus and Strongylocentron1s intermedius, in Japan. Frontiers in Marine Science 2021;8. https://www.frontiersin.org/articles/10.3389/fmars.202l.802754 (23 May 2023, date last accessed).

Hakim JA, Green GBH, Watts SA et al. Microbial Composition and Genes for Key Metabolic Attributes in the Gut Digesta of Sea Urchins Lytechinus variegatus and Strongylocentrotus purpuratus Using Shotgun Metagenomics. CJMB 2021;43(2):978–95. 10.3390/cimb43020070.

Hakim JA, Koo H, Kumar R et al. The gut microbiome of the sea urchin, Lytechinus variegatus, from its natural habitat demonstrates selective attributes of microbial taxa and predictive metabolic profiles. FEMS Microbiology Ecology 2016;92(9):fiwl 46. 10.1093/femsec/fiwl46.

Hakim JA, Morrow CD, Watts SA et al. High-throughput amplicon sequencing datasets of the metacommunity DNA of the gut microbiota of naturally occurring and laboratory aquaculture green sea urchins Lytechinus variegatus. Data in Brie/2019;26:104405. 10.1016/j.dib.2019.104405.

Hamidi B, Wallace K, Vasu C et al. Wd-test: robust distance-based multivariate analysis of variance. Microbiome 2019;7(1):51. https://doi.org/10.ll86/s40168-019-0659-9.

Hoegh-Guldberg O, Bruno JF. The Impact of Climate Change on the World’s Marine Ecosystems. Science 2010;328(5985):1523–8. 10.1126/science.1189930.

Holland ND. Digestive system in regular sea urchins. In: Developments in Aquaculture and Fisheries Science. n.p.: Elsevier, 2020, 43. 147–63. 10.1016/B978-0-12-819570-3.00008-l.

Hwengwere K, Gregson BH, Salter SJ et al. The effects of feeding guild, seasonality, and warming on the gut microbiomes of Antarctic echinoderms. BMC Microbial published online 12 May 2026. 10.1186/sl2866-026-05114-4.

Kapsenberg L, Hofmann GE. Signals of resilience to ocean change: high thermal tolerance of early stage Antarctic sea urchins (Sterechinus neumayeri) reared under present-day and future pCO2 and temperature. Polar Biol 2014;37(7):967–80. 10.1007/s00300-014-1494-x.

Kawato S, Nozaki R, Kondo H et al. Metagenome-assembled genomes of three Hepatoplasmataceae provide insights into isopod-mollicute symbiosis. Access Microbiology 2024;6(2). 10.1099/acrni.0.000592.v3.

Ketchum RN, Smith EG, Vaughan GO et al. Unraveling the predictive role of temperature in the gut microbiota of the sea urchin Echinometra sp. EZ across spatial and temporal gradients. Molecular Ecology 2021;30(15):3869–81. 10.1111/mec.15990.

Lahti L, Shetty S. microbiome: Microbiome analytics. R package. Bioconductor, 2017. 10.18129/B9.bioc.rnicrobiome.

Lasker R, Giese AC. NUTRITION OF THE SEA URCHIN, STRONGYLOCENTROTUS PURPURATUS. The Biological Bulletin 1954;106(3):328–40. 10.2307/1538767.

Lawrence JM, Lawrence AL, Watts SA. Ingestion, digestion, and digestibility of regular sea urchins. In: Developments in Aquaculture and Fisheries Science. n.p.: Elsevier, 2020, 43.165–90. 10.1016/B978-0-12-8l9570-3.00009-3.

Li S, Young T, Archer Set al. Mapping the Green-Lipped Mussel (Perna canaliculus) Microbiome: A Multi Tissue Analysis of Bacterial and Fungal Diversity. Curr Microbiol 2022;79(3):76. 10.1007/s00284-021-02758-5.

Lilli G, Sirot C, Campbell H et al. Geographic origin and host’s phylogeny are predictors of the gut mucosal microbiota diversity and composition in Mediterranean scorpionfishes (Scorpaena spp.). Front Mar Sci 2023;10:1286706. 10.3389/fmars.2023.1286706.

Liu C, Liu M, Wang Yet al. Insights into the Gut Microbiota of the Freshwater Crab Sinopotamon planum across Three Seasons and Its Associations with the Surrounding Aquatic Microbiota. Diversity 2023;15(4):519. 10.3390/d15040519.

Lozada M, Dieguez MC, Garcia PE et al. Microbial communities associated with kelp detritus in temperate and subantarctic intertidal sediments. Science of The Total Em1ironment 2023;857:159392. 10.1016/j.scitotenv.2022.159392.

Manna S, Das D, Saha A et al. Consequence of Climate Change on Biodiversity and Biome of Antarctica –A Short Review. Journal of Climate Change 2023;9:11–5. 10.3233/JCC23001l.

Marangon E, Laffy PW, Bourne DG et al. Microbiome-mediated mechanisms contributing to the environmental tolerance ofreef invertebrate species. Mar Bio/ 2021;168(6):89. 10.1007/s00227-021-03893-0.

Martin M. Cutadapt removes adapter sequences from high-throughput sequencing reads. EMBnetJournal 2011;17(1):art. 1. 10.14806/ej.17.l.200.

Matsuoka K, Skoglund A, Roth G, de Pomereu J, Griffiths H, Headland R, Herried B, Katsumata K, Le Brocq A, Licht K, Morgan F, Neff PD, Ritz C, Scheinert M, Tamura T, Van de Putte A, van de Broeke M, von Deschwanden A, Deschamps-Berger C, Van Liefferinge B, Tronstad S, Melvrer Y (2021) Quantarctica, an integrated mapping environment for Antarctica, the Southern Ocean, and sub Antarctic islands. Environmental Modelling and Software, 140, pp.105015. doi: 10.1016/j.envsoft.2021.105015

Mcclintock J. Trophic biology of antarctic shallow-water echinoderms. Mar Ecol Prog Ser 1994;111:191–202. 10.3354/meps111191.

Menabit S, Lavin P, Begun T et al. Organ-specific bacterial communities of the soft-shell clam Mya arenaria (Linnaeus, 1758) and adjacent sediments in the Black Sea. Front Mar Sci 2025;12:1659674. 10.3389/fmars.2025.1659674.

Michel LN, Danis B, Dubois P et al. Increased sea ice cover alters food web strncnire in East Antarctica. Sci Rep 2019;9(1):8062. 10.1038/s41598-019-44605-5.

Michel LN, David B, Dubois P et al. Trophic plasticity of Antarctic echinoids under contrasted environmental conditions. Polar Biol 2016;39(5):913–23. 10.1007/s00300-015-1873-y.

Morley SA, Suckling CC, Clark MS et al. Long-term effects of altered pH and temperature on the feeding energetics of the Antarctic sea urchin, Sterechinus neumayeri. Biodiversity 2016;17(1-2):34– 45. 10.1080/14888386.2016.1174956.

Neu AT, Allen EE, Roy K. Defining and quantifying the core microbiome: Challenges and prospects. Proc Natl Acad Sci USA 2021;118(51):e2104429118. 10.1073/pnas.2104429118.

Nunes CDAP, Jangoux M. Reproductive cycle of the spatangoid echinoid Echinocardium cordatum (Echinodermata) in the southwestern North Sea. Invert.ebr Reprod Dev 2004;45:41–57. 10.1080/07924259.2004.9652572.

Oksanen J, Blanchet G, Friendly M. Package “Vegan.” 2 Apr. 2019.

Parada AE, Needham DM, Fuhrman JA. Every base matters: assessing small subunit rRNA primers for marine microbiomes with mock communities, time series and global field samples. Environ Microbial 2016;18(5):1403–14. 10.1111/1462-2920.13023.

Park JY, Jo JW, An YJ et al. Alterations in sea urchin (Mesocentrotus nudus) microbiota and their potential contributions to host according to barren severity. Np} Biofilms Microbiomes 2023;9(1):83. 10.1038/s41522-023-00450-z.

Pascoe EL, Hauffe HC, Marchesi JR et al. Network analysis of gut microbiota literature: an overview of the research landscape in non-human animal studies. The ISME Journal 2017;11(12):2644–51. 10.1038/ismej.2017.133.

Pinnow N, Chibani CM, Giillert S et al. Microbial community changes correlate with impaired host fitness of Aurelia aurita after environmental challenge. Anim Microbiome 2023;5(1):45. 10.1186/s42523-023-00266-4.

Redelinghuys S, Emami-Khoyi A, Matcher Get al. Gut Microbial Diversity and Genome-Wide Variation of the Cape Sea Urchin ( Parechinus angulosus) Across a Thermal Gradient. Austral Ecology 2025;50(10):e70118. 10.1111/aec.70118.

Rochette NC, Catchen JM. Deriving genotypes from RAD-seq short-read data using Stacks. Nat Protoc 2017;12(12):2640–59. 10.1038/nprot.2017.123.

Rodríguez-Barreras R, Tosado-Rodríguez EL, Dominicci-Maura A et al. Effects of temperature and size class on the gut digesta microbiota of the sea urchin Tripneustes ventricosus. PeerJ2024;12:e18298. 10.7717/peerj.18298.

Rodriguez-Barreras R, Tosado-Rodriguez EL, Godoy-Vitorino F. Trophic niches reflect compositional differences in microbiota among Caribbean sea urchins. PeerJ 2021;9:el2084. 10.7717/peerj.12084.

Rossi L, Sporta Caputi S, Calizza E et al. Antarctic food web architecture under varying dynamics of sea ice cover. Sci Rep 2019;9(1):12454. 10.1038/s41598-019-48245-7.

Ruiz-Barrionuevo JM, Kardas E, Rodriguez-Barreras R et al. Shifts in the gut microbiota of sea urchin Diadema antillarum associated with the 2022 disease outbreak. Front Microbiol 2024;15:1409729. 10.3389/fmicb.2024.1409729.

Schwob G, Cabrol L, Poulin E et al. Characterization of the Gut Microbiota of the Antarctic Heart Urchin (Spatangoida) Abatus agassizii. Front Microbiol 2020;11:308. 10.3389/fmicb.2020.00308.

Schwob G, Delleuze M, Motreuil S et al. Gut microbiome plasticity and host resistance in response to ocean warming in sub-Antarctic sea urchins. BMC Biol 2025;23(1):343. 10.1186/sl2915-025-02448-9.

Shan E, Yu Z, Cong X et al. Gut microbial community plasticity as a climate shield mediating sea cucumber resilience to ocean acidification and wanning. JSME Communications 2025;5(1):ycafl88. 10.1093/ismeco/ycafl88.

Shenhav L, Thompson M, Joseph T et al. FEAST: fast expectation-maximization for microbial source tracking. Nature Methods 2019;16:1–6. 10.1038/s41592-019-0431-x.

Siegert M, Atkinson A, Banwell A et al. The Antarctic Peninsula Under a l.5°C Global Warming Scenario. Front Environ Sci 2019;7:102. 10.3389/fenvs.2019.00102.

Smith CCR, Snowberg LK, Gregory Caporaso J et al. Dietary input of microbes and host genetic variation shape among-population differences in stickleback gut microbiota. The ISME Journal 2015;9(11):2515–26. 10.1038/ismej.2015.64.

Smith KE, Sen Gupta A, Burrows MT et al. Ocean extremes as a stress test for marine ecosystems and society. Nat Clim Chang 2025;15(3):231–5. 10.1038/s41558-025-02269-2.

Sommers P, Darcy JL, Porazinska DL et al. Comparison of Microbial Communities in the Sediments and Water Columns of Frozen Cryoconite Holes in the McMurdo Dry Valleys, Antarctica. Front Microbial 2019;10:65. 10.3389/fmicb.2019.00065.

Sonnega S, Sheriff MJ. Harnessing the gut microbiome: a potent.ial biomarker for wild animal welfare. Front Vet Sci 2024;11:1474028. 10.3389/fvets.2024.1474028.

Syukur S, Richmond J, Majzoub ME et al. Not all parents are the same: Diverse strategies of symbiont transmission in seaweeds. Environmental Microbiology 2024;26(1):el6564. 10.1111/1462-2920.16564.

Tamaki H, Wright CL, Li X et al. Analysis of 16S rRNA Arnplicon Sequencing Options on the Roche/454 Next-Generation Titanium Sequencing Platform. PLOS ONE 2011;6(9):e25263. 10.1371/joumal.pone.0025263.

Teeling H, Fuchs BM, Becher D et al. Substrate-Controlled Succession of Marine Bacterioplankton Populations Induced by a Phytoplankton Bloom. Science 2012;336(6081):608–1l. 10.1126/science.1218344.

Tonelli M, Signori CN, Bendia A et al. Climate Projections for the Southern Ocean Reveal Impacts in the Marine Microbial Communities Following Increases in Sea Surface Temperature. Front Mar Sci 2021;8:636226. 10.3389/fmars.2021.636226.

Trevelline BK, Fontaine SS, Hartup BK et al. Conservation biology needs a microbial renaissance: a call for the consideration of host-associated microbiota in wildlife management practices. Proc R Soc B 2019;286(1895):20182448. https://doi.org/10.l098/rspb.2018.2448.

Voolstra CR, Ziegler M. Adapting with Microbial Help: Microbiome Flexibility Facilitates Rapid Responses to Environmental Change. BioEssays 2020;42(7):2000004. 10.1002/bies.202000004.

Wang Y, Smith HK, Goossens E et al. Diet diversity and environment determine the intestinal microbiome and bacterial pathogen load of fire salamanders. Sci Rep 2021;11(1):20493. 10.1038/s41598-021-98995-6.

Wei Z, Meng L, Du Set al. Metabolic potentials of the gut microbes in Antarctic krill (Euphausia superba). mSystems 2025;10(9):e00377–25. 10.1128/msystems.00377-25.

West AG, Waite DW, Deines Pet al. The microbiome in threatened species conservation. Biological Conservation 2019;229:85–98. 10.1016/j.biocon.2018.11.016.

Yao Q, Yu K, Liang Jet al. The Composition, Diversity and Predictive Metabolic Profiles of Bacteria Associated With the Gut Digesta of Five Sea Urchins in Luhuitou Fringing Reef (Northern South China Sea). Frontiers in Microbiology 2019;10. https://www.frontiersin.org/articles/10.3389/fmicb.2019.01168 (27 Jan. 2023, date last accessed).

Yu PC, Sewell MA, Matson PG et al. Growth Attenuation with Developmental Schedule Progression in Embryos and Early Larvae ofSterechinus neumayeri Raised under Elevated CO2. PLoS ONE 2013;8(1):e52448. 10.1371/journal.pone.0052448.

Yuan Z, Hong J, Khan Jet al. Stochastic processes govern gut bacterial community assembly in a Schistosoma mansoni-transmitting snail, Biomphalaria straminea. PLoS Negl Trop Dis 2025;19(2):e0012828. 10.1371/journal.pntd.0012828.

Zhang Z, Yang Q, Liu H et al. Potential Functions of the Gut Microbiome and Modulation Strategies for Improving Aquatic Animal Growth. Reviews in Aquaculture 2025;17(1):el2959. 10.1111/raq.12959.

Zheng Y, Wang F, JiangYet al. The Multifaceted Role of Gut Microbiota in Sea Urchin Digestion: Diversity, Function, Symbiosis, and Carbohydrate Degradation. Aquaculture Research 2024;2024(1):7363987. 10.1155/2024/7363987.

