## Supplementary_data1 for "First large-scale characterization of food pellet microbiota in wild *Sterechinus neumayeri* across the Western Antarctic Peninsula: a transient, environmentally derived digestive community"

**A large-scale study of food pellet microbiota, a transient but essential community, in wild Antarctic sea urchin *Sterechinus neumayeri***

Authors: Manon Bayat^1^, Isabelle F. George^2^, Chantal de Ridder^1^, Camille Moreau^1^, Romane Lecocq^1^, Loïc N. michel^3^, Bruno Danis^1^ and Ginevra Lilli^4^

^1^Marine Biology Laboratory, Université Libre de Bruxelles, 1050 Bruxelles, Belgium

^2^Ecology of Aquatic Systems Laboratory, Université Libre de Bruxelles, 1050 Bruxelles, Belgium

^3^[**Freshwater and OCeanic science Unit of reSearch (FOCUS)**](https://www.focus.uliege.be), 4000 Liège, Belgium

^4^ Institute of Evolutionary Science of Montpellier – ISEM, CNR, IRD, Université de Montpellier, 3400, Montpellier, France

Corresponding author: [manon.bayat@gmail.com](mailto:manon.bayat@gmail.com)

*Table S1. Number (#) of Sterechinus neumayeri specimens and of environmental samples (algae, sediment, sea water) collected at each site*

| Site | Region | Expedition | # sea urchins | # environmental samples | | |
| --- | --- | --- | --- | --- | --- | --- |
|  |  |  |  | Algae | Sediment | Sea water |
| Site 1 | Dodman Island | TANGO1 | 25 | 21 | 3 | 3 |
| Site 2 | Dodman Island | TANGO1 | 25 | 9 | / | 3 |
| Site 3 | Dodman Island | TANGO1 | 25 | 18 | 3 | 3 |
| Site 4 | Blaiklock Island | TANGO1 | 25 | 3 | 3 | 3 |
| Site 5 | Blaiklock Island | TANGO1 | 25 | 3 | 3 | 3 |
| Site 6 | Blaiklock Island | TANGO1 | 25 | 3 | 3 | 3 |
| Site 7 | Melchior Island | TANGO2 | 30 | 12 | 3 | 3 |
| Site 8 | Hovgaard Island | TANGO2 | 29 | 15 | 3 | 3 |
| Site 9 | Hovgaard Island | TANGO2 | 19 | 15 | 3 | 3 |
| Site 10 | Foyn Harbor | TANGO2 | 30 | 15 | 3 | 3 |
| Site 11 | Foyn Harbor | TANGO2 | 15 | 12 | 3 | 3 |
| Site 12 | Foyn Harbor | TANGO2 | 30 | 15 | 3 | 3 |
| Site 13 | Deception Island | TANGO2 | 30 | 15 | 3 | 3 |
|  |  |  | Total: 333 | 156 | 36 | 39 |

Fig. S1 Distribution of Shannon diversity values in food pellet versus gut tissue microbiota across the 13 sampling sites. Violin plots show the density of values in each gut structure, and points represent individual samples.

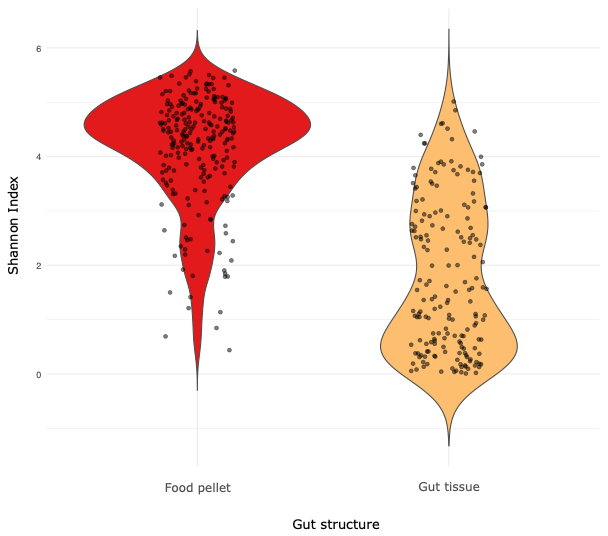

Fig. S2. Comparative analyses of food pellet and gut epithelium core microbiota. a) Bar plots showing the mean relative abundance of the core genera detected in each gut structure. Taxa not resolved to genus are reported at the lowest assigned rank (e.g., “Unclassified_Flavobacteriaceae”). b) Venn diagram showing unique and shared core genera across all samples of each type

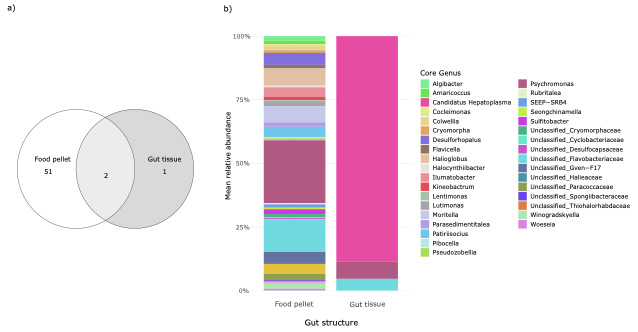

Fig. S3. Distribution of Shannon diversity values of food pellet microbiota across the 13 sampling sites. Violin plots show the density distribution of values at each site, and points represent individual samples.

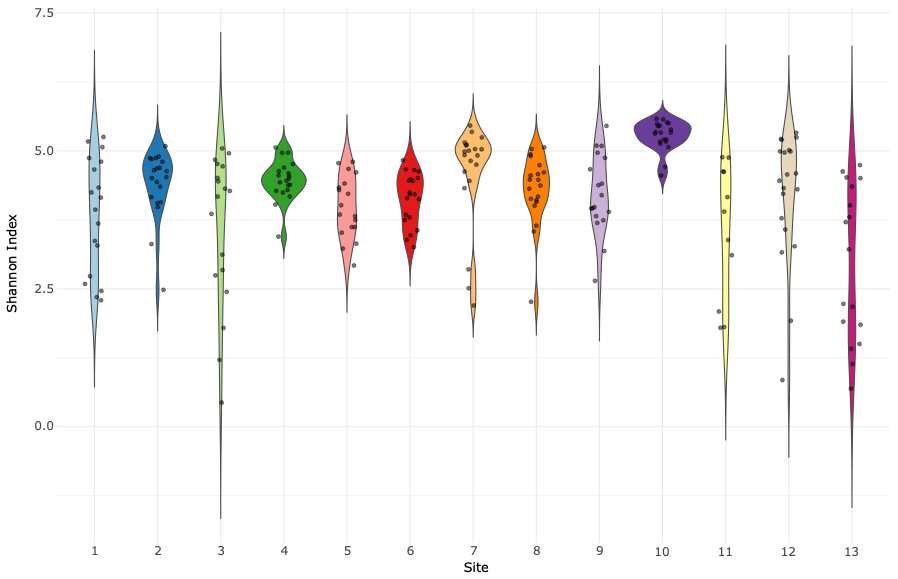

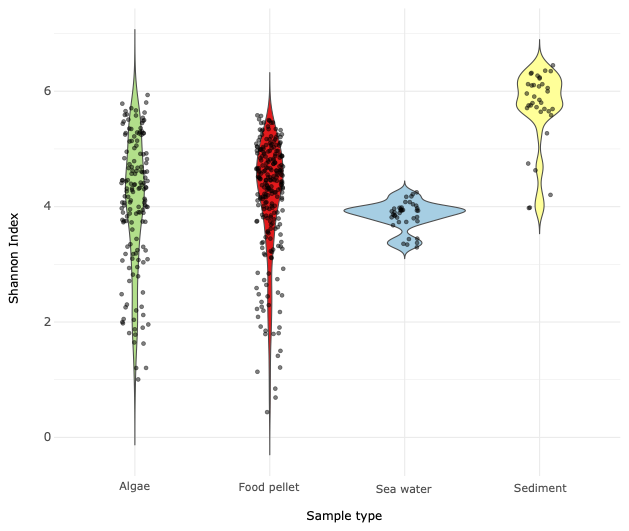

Fig. S4. Distribution of Shannon diversity values in food pellet and environmental microbiota (i.e. algae, sediment and sea water). Violin plots show the density distribution of values in each environment, and points represent each sample.

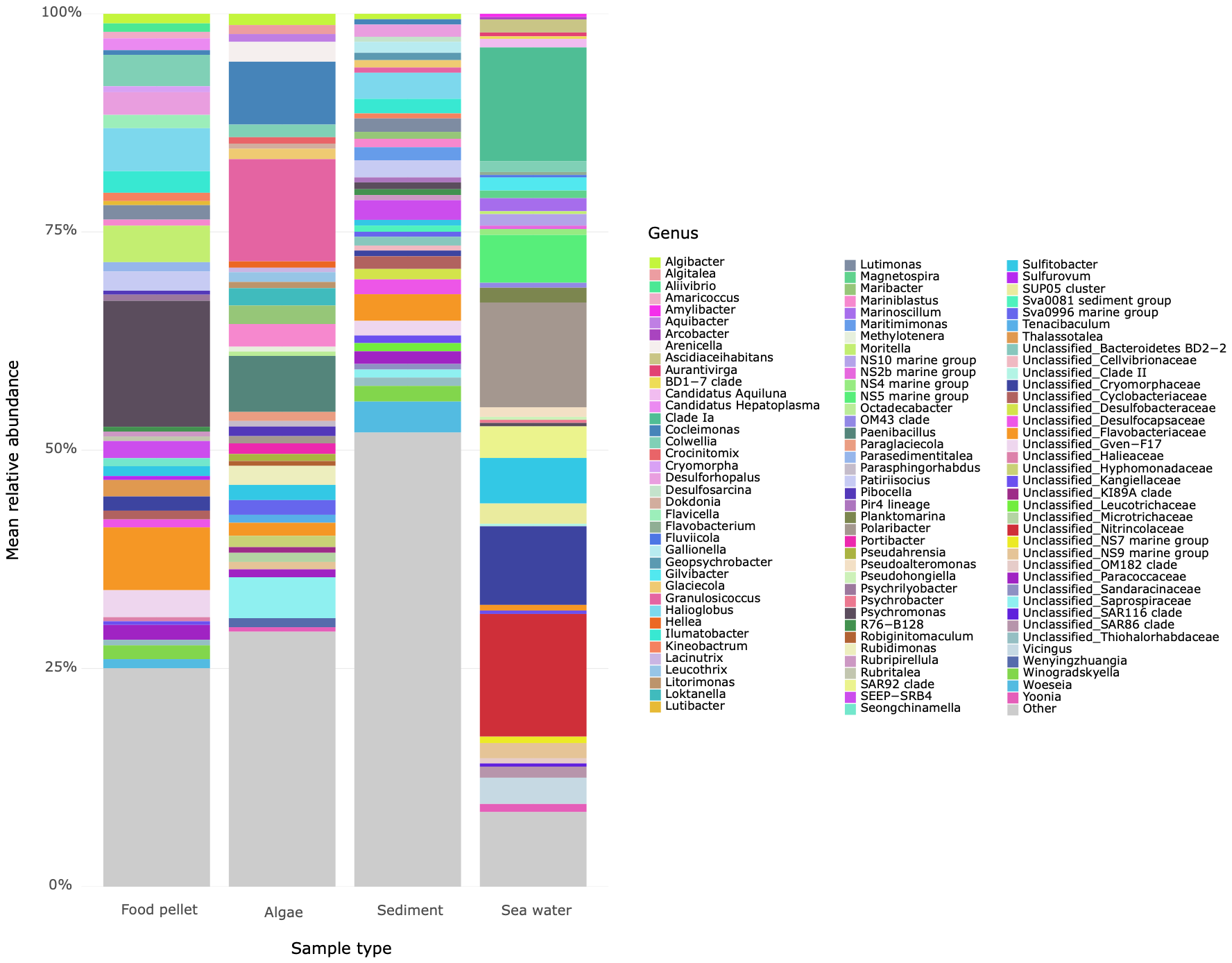

Fig. S5. Bar plots showing the mean relative abundance of the top 40 genera destecting in each sample type, i.e. food pellet, algae, sediment and sea water samples. Taxa not resolved to genus are reported at the lowest assigned rank (e.g., “Unclassified_Flavobacteriaceae”).
